# NDCP is a novel suppressor of DNA damage and apoptosis in T-cell lymphomas

**DOI:** 10.64898/2026.12.18.775246

**Authors:** Dana Koptides, Julian Tobon, Jana Opavska, Kaitlynn M. Libby, Pawel Nowialis, Reem Abdelghany, Bayan Sabripour, Jaclyn Shaw, Viacheslav Morozov, David A. Ostrov, Olga Guryanova, Alexander Ishov, Rene Opavsky

**Affiliations:** Department of Physiology and Aging, College of Medicine, University of Florida, Gainesville, FL; NCI-designated Cancer Center, University of Florida, Gainesville, FL; College of Liberal Arts and Sciences, University of Florida, Gainesville, FL; College of Agriculture and Life Sciences, University of Florida, Gainesville, FL; Department of Pathology, Immunology and Laboratory Medicine, College of Medicine, University of Florida, Gainesville, FL; Department of Pharmacology & Therapeutics, College of Medicine, University of Florida, Gainesville, FL

**Keywords:** cancer biology, gene expression, lymphoma, oncogene, cell cycle

## Abstract

Peripheral T-cell lymphomas (PTCLs) are a rare group of malignancies with poor prognosis. Limited understanding of disease drivers hampers efforts to develop more effective therapies. By analyzing primary tumors, we identified 96 genes recurrently upregulated in human PTCLs. Using a loss-of-function screen, we identified the uncharacterized gene C17orf58 as required for PTCL survival in vitro. *C17orf58* encodes a protein with a signal peptide, nuclear localization signals, a PRK07764 domain, and a Netrin-like domain (NTR). We thus termed the gene ‘*NDCP’* (Netrin-Domain-Containing-Protein). We found that NDCP is localized in the nucleus but also secreted. NDCP was not required for the proliferation of normal human T cells or for mouse development. In contrast, NDCP depletion induced DNA damage, G2/M arrest, and apoptosis in malignant T, B, and myeloid cells. Growth defects were accompanied by defective cell-cycle signaling and stress responses, and by increased PUMA (p53 upregulated modulator of apoptosis) levels. PUMA downregulation in NDCP-depleted cells suppressed apoptosis and partially restored their proliferation, suggesting a link between the proteins. This association is likely indirect, as DNA damage precedes PUMA upregulation, whose transcription is known to be activated by genotoxic stress. These findings show that NDCP suppresses DNA damage, prevents apoptosis, and is required for cancer cell proliferation, highlighting its potential for lymphoma treatment.

## 1. Introduction

Non-Hodgkin’s lymphomas (NHLs) are lymphoid cancers originating from B, T, and NK cells. While B-cell lymphomas account for most NHL cases, approximately 15% of cases in the USA are aggressive T-cell lymphomas (TCLs) [**1**]. Among them, nodal peripheral T-cell lymphomas (PTCLs) are the most frequently diagnosed, with three primary subtypes: angioimmunoblastic T-cell lymphoma (AITL), anaplastic large cell lymphoma (ALCL), and PTCL-not otherwise specified (PTCL-NOS). Patients diagnosed with PTCLs often present with multiorgan involvement, including lymph nodes, liver, spleen, bone marrow, and skin.

Because disease heterogeneity arises from differences in cellular origin, genetic alterations, molecular signatures, morphology, and antigen expression, and because suitable models develop slowly, the molecular drivers of PTCL remain incompletely understood. Nonetheless, several vulnerabilities across PTCL subtypes are clinically targeted, including NPM-ALK, a constitutively active oncogenic tyrosine kinase fusion protein that drives ALK-positive ALCL. Targeted therapy, specifically using tyrosine kinase inhibitors, is effective by inhibiting ALK signaling pathways, including STAT3, PI3K/Akt, and MEK/ERK, which drive tumor proliferation and survival [**2**].

While several other targeted approaches are used in treatment, most PTCLs are still primarily treated with conventional chemotherapy, but 5-year survival remains low at 35% [**3**]. Identification of therapeutically relevant molecular vulnerabilities in PTCL is therefore necessary to improve existing treatment.

## 2. Results

### 2.1 *C17orf58* (NDCP) is overexpressed in PTCLs and encodes a protein that is both nuclear and secreted

To uncover molecular drivers of malignant T-cell proliferation, we analyzed global gene expression profiles and identified 96 genes consistently upregulated across primary human PTCL samples (**Supplementary Fig. 1**) [**4**]. To assess their role in lymphoma proliferation, we conducted a targeted loss-of-function screen using shRNA-mediated knockdown of selected genes in the PTCL-NOS cell line, T8ML-1. While some genes were dispensable for growth (e.g., *CARM1*, *SCD*), others, including well-known pro-proliferative genes (e.g., *AURKA*, *AURKB*, *TRIP13*, *MYBL2*), were required for cellular proliferation (**Supplementary Fig. 2**). Among essential genes was an uncharacterized gene, *C17orf58*, which was consistently upregulated across all analyzed PTCL samples (**Fig. 1A, Supplementary Fig. 1**). Analysis of publicly available data [**4–6**] revealed that *C17orf58* was upregulated in various T-cell malignancies, including ALCL, Adult T–cell leukemia/lymphomas (ATLL) and T-lymphoblastic leukemia/lymphomas (TLBLs, **Fig. 1B**). Furthermore, *C17orf58* is upregulated with high frequency in TCL, Multiple myelomas, Chronic myeloid leukemia, Acute myeloid leukemia, as well as in normal human hematopoietic stem cells, but rarely in pre-B, Chronic lymphocytic leukemia, T-lymphoid, or other malignancies available in the HEMAP database [**7**] **(Supplementary Fig. 3**). Because such data suggested a potential role in cancer-associated cell cycle regulation, we next focused on functional characterization of this gene.

**Figure 1.**
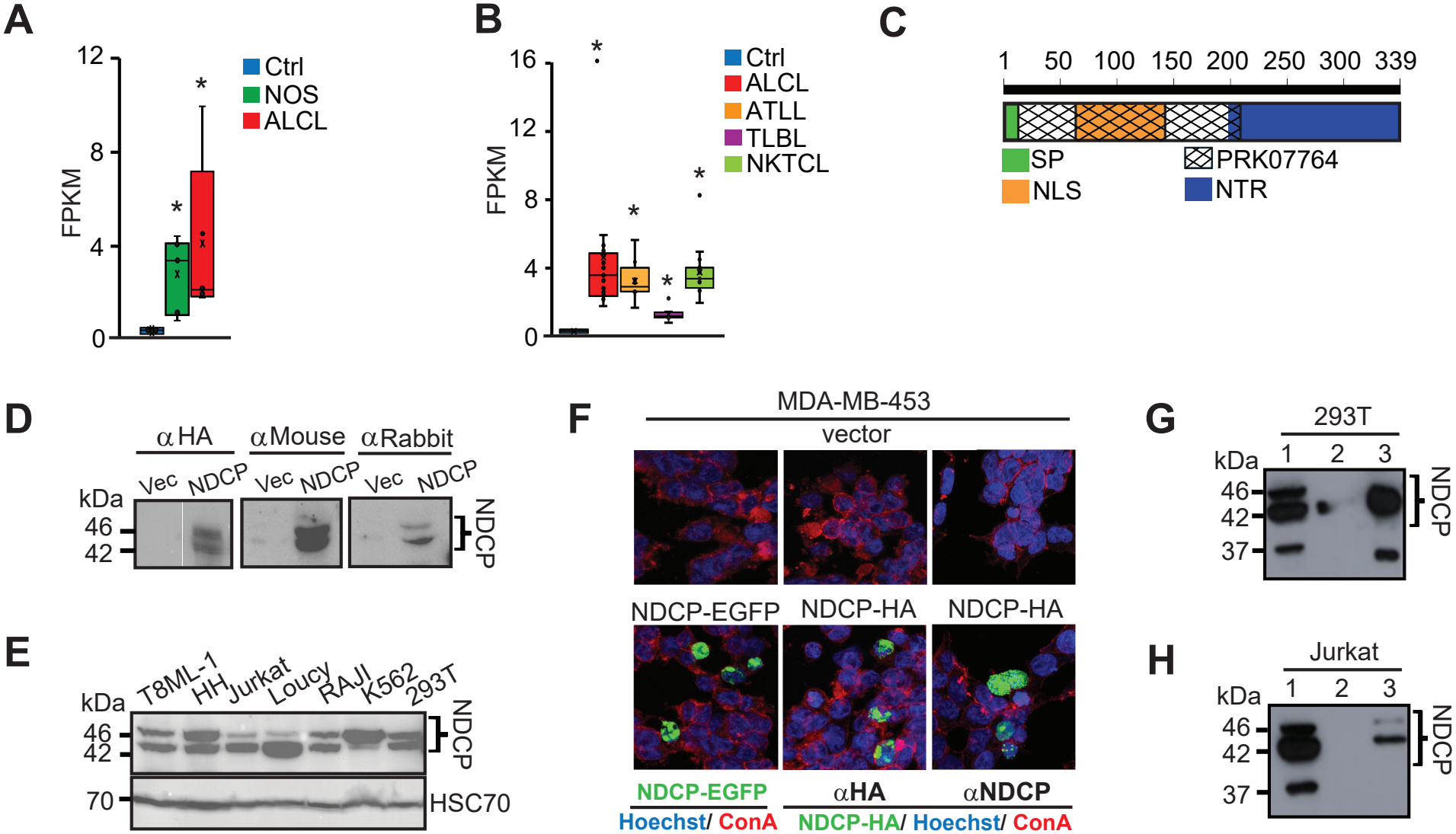
*C17ORF58* (*NDCP*) encodes nuclear and secreted proteins that is overexpressed in hematologic malignancies. **A.** *C17orf58* (Gene ID: 284018, NCBI) expression in normal human T-cells (Ctrl, n=4), PTCLs Not Otherwise Specified (NOS, n=5), and Anaplastic Large Cell Lymphomas (ALCL, n=5). Data were obtained by RNAseq and analyzed as described before [**4**]. Statistical analysis was performed by comparing individual tumors with average values obtained from control T-cells. The horizontal line represents the median of FPKM (Fragments per kilobase of transcript per million mapped reads), the bounds of the box-like range of variation, and the whiskers’ minimal and maximal values. The statistically significant differences (*p*<0.05by DESeq2) are indicated by *. **B.** *C17orf58* expression as analyzed in publicly available data sets [**4–7**]. Normal human T-cells (Ctrl, n=4), ALCL (n=21), adult T-cell leukemia/lymphomas (ATLL, n=8), T-lymphoblastic lymphomas (TLBL, n=8), natural killer T-cell lymphomas (NKTCL, n=15). Pairwise comparisons between each tumor group and controls are statistically significant (*p*<0.05 by DESeq2), indicated by *. **C.** The consensus full-length C17orf58 transcript (NM_001382359.1) encodes a 339-amino acid protein (Q2M2W7-1, Canonical; Uniprot) with a predicted molecular weight of 37 kDa, encoding a signal peptide (SP), a nuclear localization signal (NLS), PRK07764 domain, and a netrin domain (NTR). **D.** Immunoblot of NDCP expression in 293T cells transfected with either vector alone (Vec) or NDCP-3XFLAG-HA expressing construct and probed with anti-HA antibody, mouse monoclonal anti-C17orf58 antibody, or rabbit polyclonal anti-C17orf58 antibody. Bands of similar molecular weights, 42-46 kDa, were detected by all three antibodies. **E.** Immunoblot analysis of NDCP expression in protein lysates derived from T-cell lymphoma cell lines (T8ML-1, HH), acute T-cell leukemia cell lines (Jurkat, Loucy), the B-cell lymphoma cell line (RAJI), chronic myeloid leukemia cell line (K562), and human embryonic kidney cells (293T). Mouse monoclonal anti-C17orf58 antibody was used to detect NDCP. **F.** Representative confocal microscopy images of MDA-MB-453 cells transfected with either vector or NDCP-EGFP fusion protein at low transfection efficiency (left two panels). EGFP (Green), nuclei (blue, Hoechst), cell membranes (red, Concanavalin A). Representative images obtained from immunofluorescent analysis of MDA-MB-453 cells transfected with either vector or NDCP-3XFLAG-HA tagged protein, at low transfection efficiency, stained with anti-HA or anti-C17orf58 primary antibodies (green, right four panels). **G.** Immunoblot analysis of NDCP protein using anti-HA antibody in: 1. lysates prepared from 293T cells expressing NDCP-3XFLAG-HA construct, 2. conditioned medium from the same cells 3. the conditioned medium concentrated 50 times by ultrafiltration. Bands of similar molecular weights (42-46 kDa) were observed in cell lysates and in the medium. **H.** Immunoblot analysis of NDCP protein using anti-NDCP antibody in: 1. lysates prepared from Jurkat cells, 2. Jurkat conditioned medium 3. Jurkat conditioned medium, concentrated 50-fold by ultrafiltration. Bands of similar molecular weights (42-46 kDa) were observed in cell lysates and in the medium.

*C17orf58* NM_001382359.1 isoform is predicted to encode a 339-amino-acid, 37 kDa protein (**Fig. 1C, Supplementary Fig. 4**) [**8**]. The N-terminus encodes a signal peptide (SP), a nuclear localization signal (NLS) [**9, 10**], and the PRK07764 domain homologous to γ and τ subunits of bacterial DNA polymerase III (**Fig. 1C, Supplementary Fig. 4**). The C-terminus encodes the Netrin-like domain (NTR) found in Netrins - proteins involved in axon guidance (**Fig. 1C**) [**11**]. We thus termed this gene *NDCP* (**N**etrin-**D**omain-**C**ontaining **P**rotein). Using commercially available anti-C17orf58 or anti-HA antibodies, ectopic expression of HA-tagged NDCP consistently produced two predominant protein bands at ∼42 and ∼46 kDa, suggesting post-translational modification of NDCP (**Fig. 1D**). Notably, similar banding patterns were observed for endogenous NDCP across protein lysates from multiple human cell lines, including those of hematologic origin (**Fig. 1E**). Phenotypically, NDCP overexpression did not affect the growth of HEK293T (293T) or Jurkat cells (**Supplementary Fig. 5**). Analysis of MDA-MB-453 and 293T cells expressing NDCP-EGFP fusion protein revealed the majority of the EGFP signal in nuclei (**Fig. 1F, Supplementary Fig. 6**). Similarly, NDCP-3XFLAG-HA protein was detected in nuclei by both anti-HA and anti-C17orf58 antibodies, suggesting that the predicted NLS is functional (**Fig. 1F**). In addition, NDCP was secreted from cells, either when overexpressed in 293T cells or naturally by Jurkat cells, suggesting extracellular functions (**Fig. 1G, H**).

### 2.2 NDCP is required for the proliferation of malignant but not normal T cells *in vitro*

To determine whether NDCP is required for proliferation, we transduced normal human T cells (isolated from peripheral blood and stimulated with anti-CD3 and anti-CD28 antibodies in the presence of IL2) with lentiviruses expressing either *scramble* shRNA control (*Scr*) or shRNAs targeting NDCP, all co-expressing mCherry. The percentage of mCherry-positive cells remained relatively stable in all samples upon continuous culturing over 11 days, suggesting that neither *Scr* nor *NDCP-*shRNAs expression affected their proliferation (**Fig. 2A**). Real-time RT-qPCR confirmed efficient downregulation of *NDCP* mRNA (**Fig. 2B**). Similarly, *NDCP* knockdown did not affect growth of embryonically derived 293T cells (**Supplementary Fig. 7**). In contrast, T8ML-1 lymphoma cells expressing NDCP-specific shRNAs, but not *Scr*, were selected against during culturing, as the percentage of mCherry+ cells decreased over time, suggesting that NDCP downregulation impairs T8ML-1 proliferation (**Supplementary Fig. 8A**). To confirm this, we next used siRNA-mediated inhibition of NDCP in T8ML-1 cells and measured proliferation *in vitro*. Relative viability of NDCP-knocked down (*NDCP^KD^*) cells decreased by 30 – 80% when compared to controls transfected with non-targeting siRNA or non-transfected cells over the course of 3 days post-transfection (**Supplementary Fig. 8B**). Transfection of the siRNA pool resulted in ∼80% decrease in *NDCP mRNA* levels in 24 hours (**Supplementary Fig. 8C**). These data suggested that NDCP depletion inhibits the proliferation of T8ML-1 cells.

**Figure 2.**
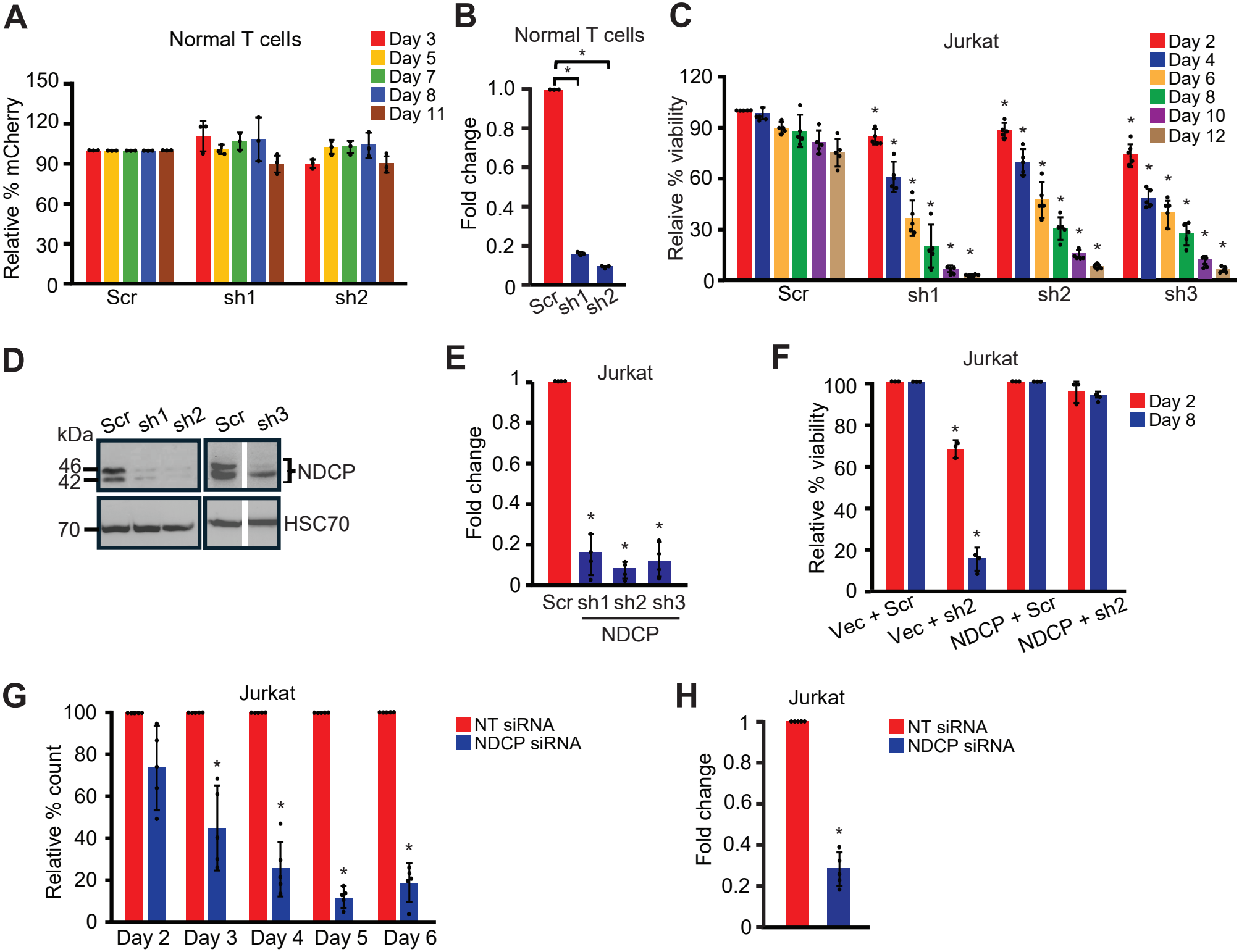
NDCP is critical for the proliferation of malignant but not normal T cells *in vitro*. **A.** Average relative percentage of mCherry expressing normal human primary T cells transduced with lentiviruses encoding scramble (Scr, control), NDCP sh1, or NDCP sh2 RNAs and co-expressing mCherry at the indicated times upon continuous culturing of cells as measured by FACS. The obtained percentages were normalized to the percentage of Scr*-*expressing cells at each time point (n=3). **B.** *NDCP* expression by qRT-PCR in samples generated in (**A**) (n=3), normalized to *GAPDH*. Data are presented as fold changes relative to the control sample. **C.** Relative viability of Jurkat cells transduced with lentiviruses encoding scramble shRNA (Scr, control), NDCP sh1, sh2, or sh3 RNAs at >99% efficiency. Viability was determined as the percentage of cells in the “live gate” in forward-scatter FACS plots at the indicated times after transduction and normalized to the Scr control at the first time point (n =5). **D.** Immunoblot analysis of NDCP expression using anti-C17orf58 mouse monoclonal antibody on cell lysates prepared from samples generated in (**C**). **E.** *NDCP* expression by qRT-PCR in samples generated in (**C**) (n=3), normalized to *GAPDH*. Data are presented as fold changes relative to the control sample. **F.** An average relative viability as measured by FACS of Jurkat cells co-transduced with empty vector (Vec) or NDCP overexpressing lentivirus (*C17orf58* coding sequence) along with scramble shRNA (Scr) or NDCP shRNA2 (targeting untranslated region of *C17orf58* gene, sh2) lentivirus normalized to the Scr samples at each condition (Vec or NDCP) (n=3). **G.** An average relative viability of Jurkat cells transfected either with a non-targeting control (NT) or siRNA pool targeting NDCP. Cell counts were obtained at the indicated times and normalized to the NT control cell counts at each time point. (n=5). **H.** *NDCP* expression by qRT-PCR in samples generated in (**G**), normalized to *GAPDH*. Data are presented as fold changes relative to the control sample (n=5).

Unlike T8ML-1, Jurkat cells can be routinely transduced with lentiviruses to >95% efficiency, allowing for straightforward cellular and molecular analysis [**4**]. Thus, we used this cell line to answer the question whether NDCP depletion affects the proliferation of other malignant T cells. As in T8ML-1 cells, *NDCP^KD^* impaired proliferation and reduced Jurkat cell viability (**Fig. 2C**). All three gene-specific shRNAs effectively downregulated NDCP, suggesting that this molecular change inhibits proliferation (**Fig. 2D, E**). Co-expression of full-length NDCP ORF, but not the vector alone, suppressed proliferative defects induced by expression of sh2 RNA (targeting the 3’ UTR of NDCP), suggesting that the proliferative defects are specific to NDCP (**Fig. 2F**). As with lentiviral shRNA-based depletion, siRNA-mediated NDCP knockdown in Jurkat cells induced proliferative defects (**Fig. 2G, H**). Importantly, NDCP depletion inhibited proliferation and induced apoptosis in other T-cell leukemia/lymphoma lines, suggesting a broad requirement for NDCP in malignant T-cell proliferation (**Supplementary Fig. 9**).

Taken together, these data suggest that NDCP may not be essential for growth of normal human T cells but is critical for malignant T-cell proliferation.

### 2.3 Ndcp is dispensable for normal mouse development

To further decipher NDCP function in proliferation *in vivo*, we next analyzed its role in normal mouse development. The mouse *Ndcp* gene (1810010H24Rik) is organized into 5 exons and is predicted to encode a 306 amino acid protein with a high degree of homology to its human counterpart, especially in the NTR domain (**Fig. 3A, Supplementary Fig. 10**). Using CRISPR approach, we generated a mouse conditional knockout allele (*Ndcp^fl^*) by flanking exons 3-5 with LoxP sites (**Fig. 3A, Supplementary Fig. 11**). Breeding of *Ndcp^fl/+^* mice with the *EIIa-Cre* transgenic strain resulted in Cre-mediated recombination between LoxP sites and the generation of a conventional knockout allele of NDCP (*Ndcp^-^).* Interbreeding of *Ndcp^+/-^* heterozygous mice yielded viable *Ndcp^-/-^* offspring born at frequencies close to Mendelian ratios, and with no obvious phenotypes (**Fig. 3B-D**). The body size and weight were similar between *Ndcp^+/+^* and *Ndcp^-/-^* littermates (**Fig. 3D, E**). Ndcp protein was missing in lungs, livers, and other tissues of *Ndcp^-/-^* mice, consistent with the successful targeting of *Ndcp* alleles (**Fig. 3F**). Differentiation of thymocytes did not appear to be affected by NDCP loss, but overall thymopoiesis appeared slightly less efficient (**Fig. 3G, H, Supplementary Fig. 12**). However, the consequences were not manifested in spleens as *Ndcp^-/-^* mice and their *wild-type* littermates had a comparable number of T-, B-, and myeloid cells in spleens (**Fig. 3I, J**).

**Figure 3.**
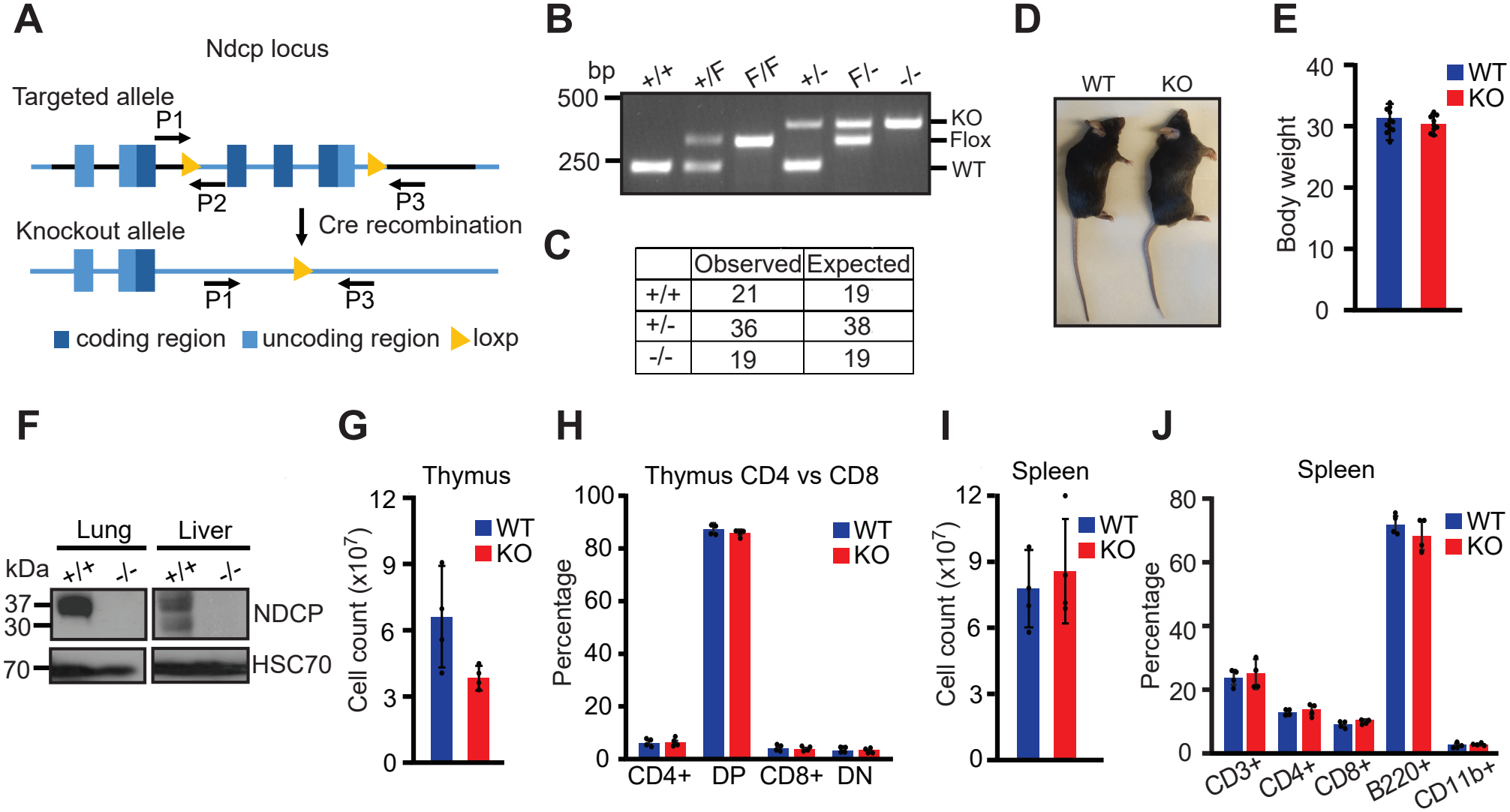
Ndcp is dispensable for normal mouse development. **A.** The schematic illustrates exons 1-5 (blue boxes; darker blue color indicates the coding sequence) of the mouse *Ndcp* gene, exons 1 and 2 after Cre-mediated excision of the “floxed” allele, positions of LoxP sites (yellow), and positions of genotyping primers (P1-P3; black arrows). P1 and P2 detect wild-type sequence and “floxed” allele; whereas P1-P3 primer pair detects conventional knockout allele. **B.** PCR genotyping was performed on DNA isolated from the mouse tails of the indicated genotypes. F represents the “floxed” allele. **C.** Summary of a genotypic analysis of offspring derived from *Ndcp^+/-^* intercrosses. **D.** Micrograph of 4-month-old *Ndcp^+/+^* (WT) and *Ndcp^-/-^* (KO) mice. **E.** The average body weight in grams of *Ndcp^+/+^* (WT) (n=10) and *Ndcp^-/-^* (KO) (n=8) mice, as measured at 4 months. **F.** An immunoblot showing Ndcp protein levels in lungs and livers of 4-month-old *Ndcp^+/+^* and *Ndcp^-/-^* mice. **G.** An average of total cell counts obtained from thymi of 4-month-old *Ndcp^+/+^* (WT) and *Ndcp^-/-^* mice (KO) (n=4 each). **H.** Bar graph summary of average percentage of CD4 and CD8 populations (CD4⁺, CD4⁺CD8⁺ double positive [DP], CD8⁺, and double negative [DN]) in the thymi of 4-month-old *Ndcp^+/+^* (WT) and *Ndcp^-/-^* (KO) mice (n=4 per genotype). **I.** An average of total cell counts obtained from spleens of 4-month-old *Ndcp^+/+^* (WT) and *Ndcp^-/-^* (KO) mice (n=4 per genotype). **J.** Bar graph summary of average percentage of immune cell populations (CD3⁺, CD4⁺, CD8⁺, B220⁺, and CD11b⁺) in the spleens of 4-month old *Ndcp^+/+^* (WT) and *Ndcp^-/-^* (KO) mice (n=4 per genotype).

Altogether, our findings demonstrate that Ndcp is dispensable for normal pre- and postnatal mouse development, and its loss only mildly affects T-cell development.

### 2.4 NDCP depletion disrupts cancer cell cycle progression and induces apoptosis

To determine how NDCP depletion inhibits proliferation, we next transfected Jurkat cells with either a non-targeting control or an NDCP siRNA pool. Forty-eight hours later, we performed BrdU pulse and analyzed cellular uptake by staining cells with anti-BrdU antibody and 7-AAD dye, followed by FACS. This analysis revealed a severe reduction in BrdU-positive cells in *NDCP^KD^* Jurkat cells compared to the controls, suggesting a significant decrease in cells competent to enter S phase (**Fig. 4A, B**). Importantly, most remaining cells accumulated in G2/M phase, suggesting that NDCP absence causes mitotic defects (**Fig. 4A, B**). These cell cycle defects were accompanied by an increase in the percentage of dead cells in *NDCP^KD^* cells (**Fig. 4A, B**). A parallel analysis showed a 70-fold increase in the percentage of Annexin V-positive cells, indicating increased phosphatidylserine externalization and apoptosis (**Fig. 4C, D**). As with siRNA, shRNA-mediated NDCP downregulation decreased S -phase progression, induced G2/M arrest, and apoptosis at days 4 and 5 after transduction (**Fig. 4E-H, Supplementary Fig. 13**). In addition, similar cell cycle defects were observed in myeloid and B-cell malignancies (**Supplementary Fig. 14).** Next we examined the possible role of the secreted NDCP in malignant T-cell growth in vitro. Concentrated conditioned medium from cells overexpressing NDCP-3XFLAG-HA protein added in different ratios to the Jurkat cells did not affect their proliferation (**Supplementary Fig. 15A**). Moreover, adding various amounts of concentrated NDCP-3XFLAG-HA did not suppress the proliferative defects observed in *NDCP^KD^* Jurkat cells, suggesting that exogenous protein cannot compensate for cell-intrinsic depletion (**Supplementary Fig. 15B**). Hence, the secreted NDCP may not directly contribute to the cell growth, and its role remains unclear.

**Figure 4.**
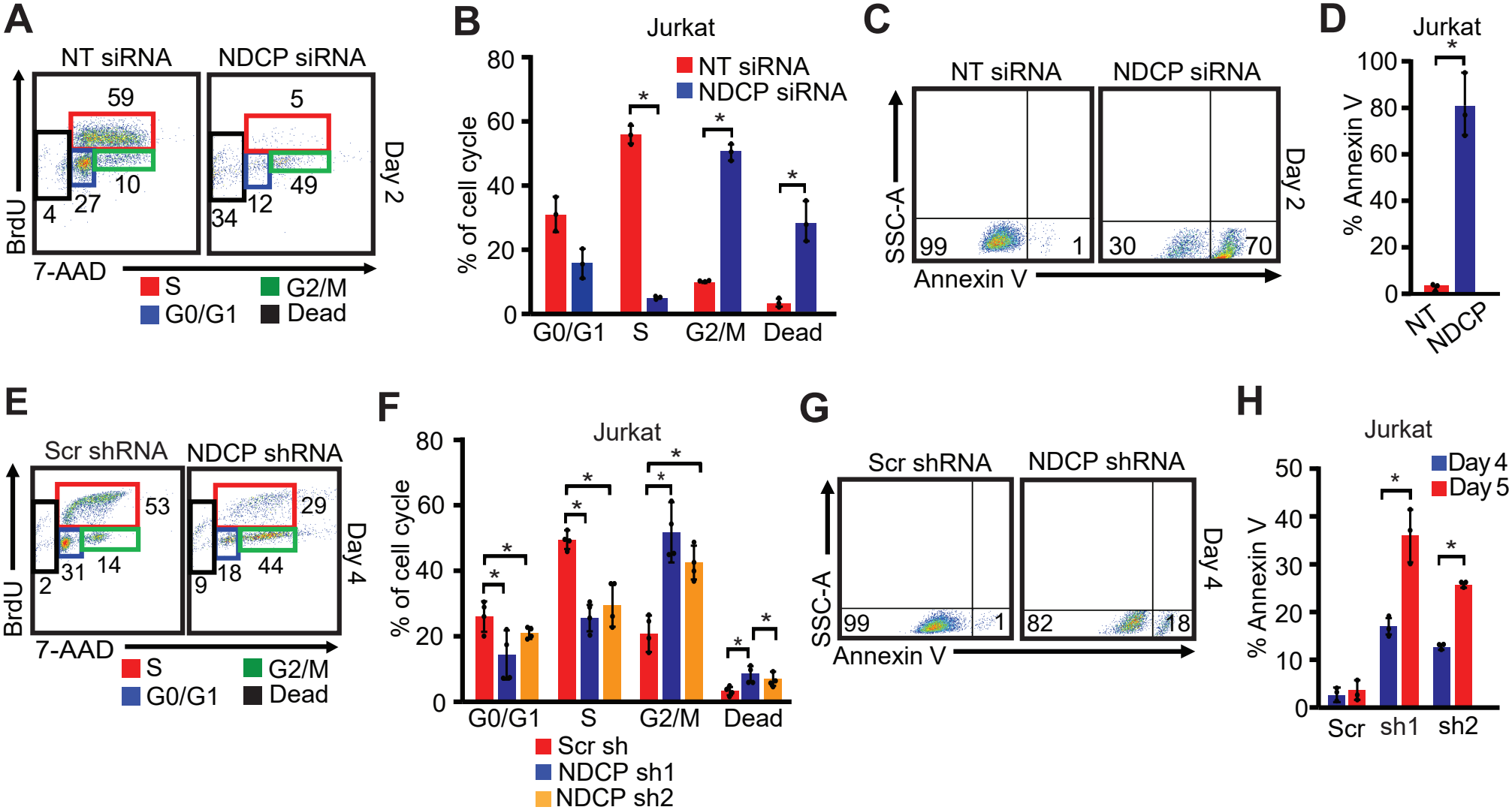
NDCP depletion disrupts cancer cell cycle progression and induces apoptosis. **A.** A representative example of FACS diagrams obtained from cell cycle analysis of Jurkat cells transfected either with a non-targeting control (NT) or siRNA pool targeting NDCP. The indicated percentages of cells in the G0/G1 (blue), S (red), G2/M (green) phases, and dead cells (black) were determined by BrdU incorporation and 7-ADD staining at 48h after transfection. **B.** An average percentage obtained from the cell cycle analysis of samples prepared as in (**A**) (n=3). **C.** Representative examples of FACS diagrams obtained from Annexin V staining analysis of Jurkat cells prepared as in (**A**). The percentages of cells are indicated in diagrams. **D.** An average percentages obtained from Annexin V binding experiments on samples prepared as in (**A**) (n=3). **E.** A representative example of FACS diagrams obtained from cell cycle analysis of Jurkat cells transduced with lentivirus expressing shRNA against either scramble (Scr) or NDCP, as determined at 4 days after transduction. **F.** An average percentage obtained from the cell cycle analysis of samples prepared as in (**E**) using scr shRNA and NDCP sh1 or sh2 RNAs (n=3). **G.** Representative examples of FACS diagrams obtained from Annexin V staining analysis of Jurkat cells prepared as in (**E**). The percentages of cells are indicated in diagrams. **H.** An average percentage obtained from Annexin V staining analysis on samples prepared as in (**E**) using scr shRNA and NDCP sh1 or sh2 RNAs (n=3).

Thus, NDCP downregulation, likely due to suppression of its nuclear functions, broadly inhibits proliferation in hematologic cell lines by compromising S-phase progression, inducing G2/M arrest, and promoting apoptosis.

### 2.5 NDCP is required to prevent DNA damage in malignant T cells

To determine whether G2/M arrest could be induced by genotoxic stress, such as single-strand (SSBs) or double-strand breaks (DSBs), we next measured key markers of DNA damage in NDCP-deficient Jurkat cells. DSBs markers CHK-2 (P-T68) and H2AX (P-S139) were significantly up-regulated in *NDCP^KD^* cells (**Fig. 5A, B**,). In contrast, SSBs marker CHK-1 (P-S345), or other DNA repair markers, such as p53 or BRCA1 (P-S1524), were not increased in *NDCP^KD^* cells (**Fig. 5A**). Given that phosphorylation of CHK-2 and H2AX is typically mediated by activated ATM or ATR kinases, we next measured their levels in *NDCP^KD^* cells. ATR (P-S428) but not ATM (P-Ser1981) was upregulated in *NDCP^KD^* cells, suggesting that CHK-2 and H2AX phosphorylation are ATR-mediated (**Fig. 5A, C**). However, the critical marker for active DNA repair of stalled forks – phosphorylation of Replication Protein A2 at Serine 33 (RPA2 -P-S33) – was not affected, implying that no active DNA repair is ongoing in *NDCP^KD^* cells (**Fig. 5C**). Altogether, these data suggest that NDCP depletion results in impairment of cell cycle progression and extensive DNA damage, leading to cell death. To determine the sequence of events associated with NDCP depletion, we next evaluated DNA damage markers along with MitoTracker Red CMXRos (CMX-Ros) cell staining over time. CMX-Ros binds to intact inner mitochondrial membranes, while decrease in mitochondrial membrane potential, an early marker of intrinsic apoptosis, leads to decreased fluorescence intensity of stained cells. Our analyses showed that *NDCP* levels were reduced at day 2 post-transduction (**Fig. 5D)** with viability significantly decreased at day 4 and thereafter (**Fig. 5E**) along with the reduced percentage of CMX-Ros+ cells (**Fig. 5F, Supplementary Fig. 16**). Meanwhile, the DNA damage markers (P-Chk-2, γ-H2AX) were upregulated at day 3 and thereafter (**Fig. 5G, Supplementary Fig. 17**). Taken together, these observations suggest that DNA damage in NDCP-depleted cells precedes and likely causes early apoptotic changes. Thus, NDCP function in malignant T cells appears to be linked to protection of genome integrity.

**Figure 5.**
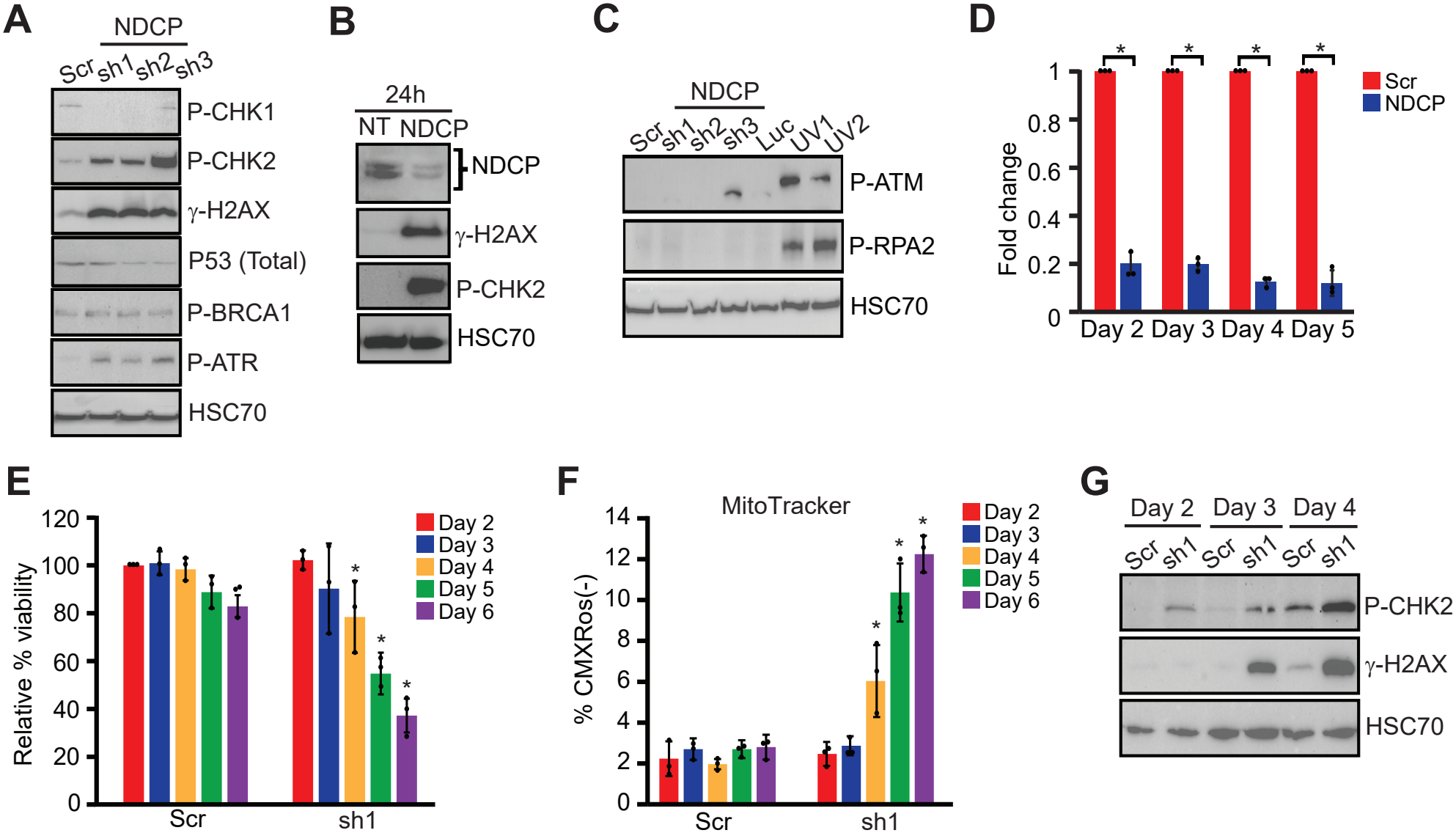
NDCP is required to prevent DNA damage in Jurkat cells. **A.** Immunoblot of lysates from Jurkat cells transduced with lentivirus expressing shRNAs against either scramble (Scr) or NDCP and analyzed 3 days after transduction. The expression levels of proteins associated with DNA damage were assessed by probing for p-CHK1, p-CHK2, γ-H2AX, p53, p-BRCA1, and p-ATR. HSC70 served as a loading control. **B.** Jurkat cells transfected either with a non-targeting control (NT) or siRNA pool targeting NDCP were harvested 24 hours after transfection. The expression levels of proteins associated with DNA damage were examined by immunoblotting for NDCP, p-CHK2, and γ-H2AX. **C.** Immunoblot analysis of markers of DNA damage on cells prepared as in (**A**). The expression levels of p-ATM and p-RPA2 are shown. Jurkat cells exposed to different UV levels for 2 hours were used as controls. **D.** *NDCP* expression by qRT-PCR in cell lysates generated from Jurkat cells transduced with scramble shRNA or NDCP shRNA1 and collected at indicated time points. Data are normalized to *GAPDH* and are presented as fold changes relative to the control sample. (n=3) **E.** Relative viability of Jurkat cell samples generated as in **(D)**, as measured by FACS. Data are normalized to the control sample (Scr) at the first time point. (n=3) **F.** Average percentage of Jurkat cells prepared as in (**D**) staining negative for MitoTracker CMXRos [CMXRos(-)] as measured by FACS at indicated time points. (n=3) **G.** Immunoblot analysis of Jurkat cell lysates generated from samples as in **(D).** DNA damage marker analysis of p-CHK2, and γ-H2AX at indicated time points is shown.

### 2.6 NDCP depletion deregulates pathways involved in cellular stress responses and apoptosis

To determine molecular changes associated with cell defects, we next compared global gene expression in Jurkat *NDCP^KD^* and Jurkat*^scr^* by RNA-seq (n = 4/group). Data analysis using Cuffdiff identified 14,268 genes changed in expression in *NDCP^KD^* cells (**Supplementary Table 1**). Gene Set Enrichment Analysis (GSEA) identified several deregulated pathways involved in proliferation and cell death, consistent with observed cellular phenotypes (**Fig. 6A, B**). *Apoptosis* was the most significantly activated pathway in *NDCP^KD^* cells. Similarly, the *p53 pathway*, involved in DNA damage and repair, stress response, cell cycle arrest, and apoptosis, was activated in *NDCP^KD^* cells (**Fig. 6A, B**). We also observed activation of *TGF-beta signaling*, which has proapoptotic function in T cells. In addition, *MYC and E2F target* pathways required for G1/S transition were suppressed. Several pathways commonly associated with cell survival and stress adaptation, including *TNF-*α *signaling via NF-*κ*B, KRAS signaling*, and *Hedgehog signaling*, were also activated, potentially reflecting compensatory responses to apoptotic stress. NDCP depletion also deregulated metabolic pathways, including *cholesterol homeostasis, fatty acid metabolism*, and *bile acid metabolism*, as well as stress-response pathways, including *hypoxia signaling* and the *unfolded protein response*. We next analyzed gene expression changes and found that average levels of 1,742 genes differed significantly between Jurkat *NDCP^KD^* and Jurkat*^scr^* control (p < 0.05 and |log₂FC| > 0.3). Of these, 1,007 were upregulated and 735 downregulated in *NDCP^KD^* cells (**Fig. 6C, Supplementary Table 2**). Notably, the most downregulated gene was *NDCP* itself, indicating efficient depletion (**Fig. 6C**). To further dissect relevant molecular changes, we focused on genes consistently affected in the same direction across all four *NDCP^KD^* samples. Such analysis identified 37 genes upregulated and 11 downregulated in all replicates of *NDCP^KD^* cells relative to controls (**Fig. 6D**). *Enrichr* analysis of the 37 consistently upregulated genes in *NDCP^KD^* cells identified the *Unfolded Protein Response* pathway as the most significantly enriched category, with overlapping genes including PUMA, STC2, CHAC1, ATF3, and VEGFA. (**Fig. 6E**). This pathway is activated in cells experiencing endoplasmic reticulum stress due to accumulation of misfolded proteins. In addition, upregulation of various signaling (e.g., *Hedgehog*, *TNF-*α *via NF-B*) and metabolic pathways (*Cholesterol Homeostasis*, Glycolysis) was consistent with GSEA using the whole gene set (**Fig. 6A, E**). *Enrichr* analysis of downregulated genes identified the *Hallmark UV Response Down* signature as the most significantly enriched category, including genes such as *PRKAR2B, ITGB3, and SDC2,* which are also typically downregulated following UV irradiation. (**Fig. 6F**). Thus, NDCP is linked to the negative regulation of various stress responses, including apoptosis, the G2/M checkpoint, the endoplasmic reticulum pathway, p53 signaling, and immunity.

**Figure 6.**
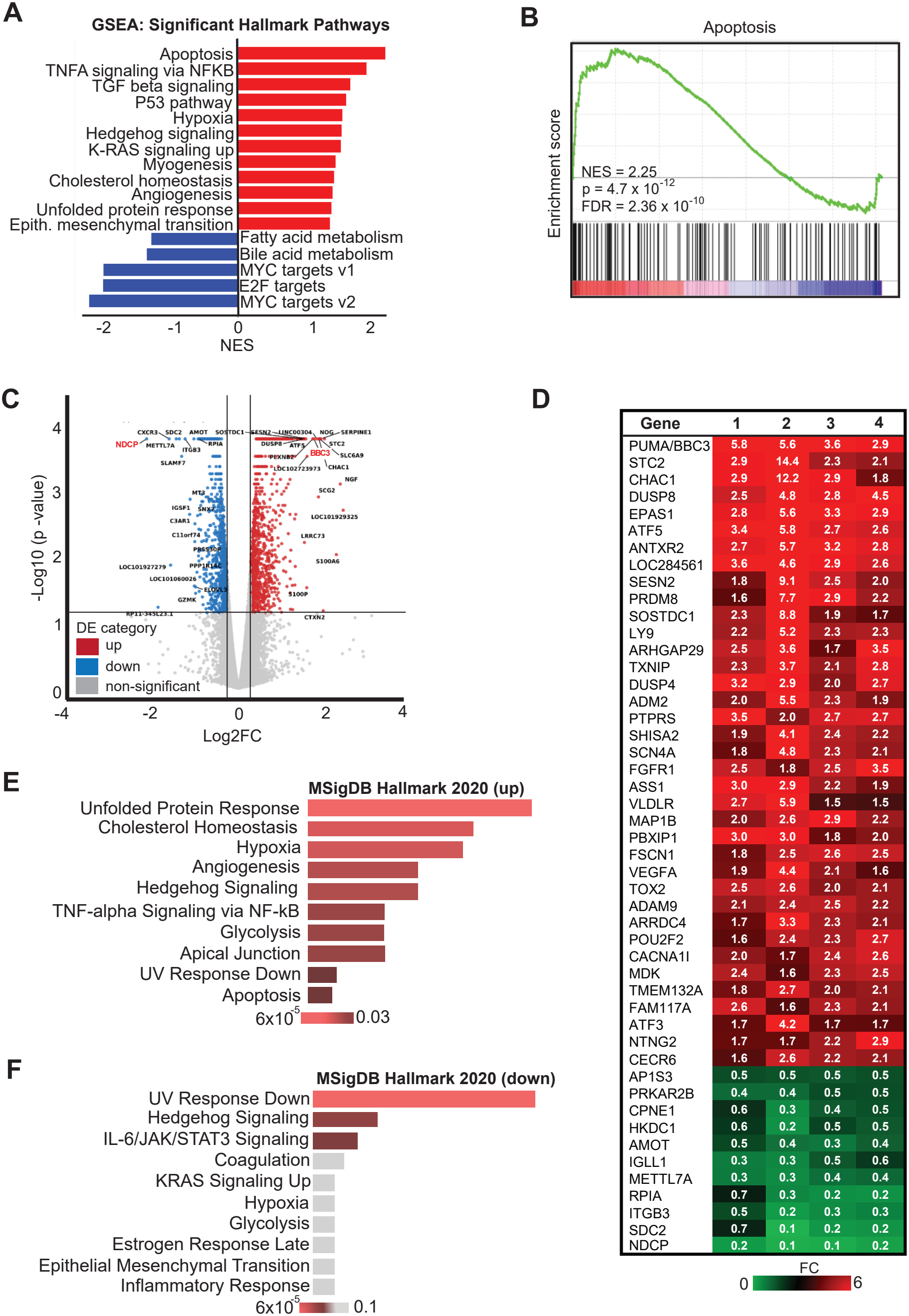
NDCP depletion deregulates pathways involved in cell stress responses. **A.** GSEA performed using data on 14,266 genes derived from RNA-seq analysis and identified by Cuffdiff as differentially expressed between Jurkat cells expressing Scramble shRNA and NDCP shRNA (n=4 for each) based on normalized enrichment scores (NES). Activated (red) and suppressed (blue) *Significant Hallmark Pathways* are shown. **B.** An example of an activated pathway (*Apoptosis*) identified by GSEA. Normalized enrichment scores (NES), false discovery rate (FDR), and p-value are shown. **C.** Volcano plot illustrating 1,007 genes significantly upregulated (red dots) and 735 genes significantly downregulated (blue dots) in Jurkat cells transduced with NDCP shRNA vs Scramble shRNA (Cuffdiff, |log₂FC| >0.3, p<0.05; n=4 for each group, FC – fold change). The top 20 upregulated and top 20 downregulated genes were annotated. Positions of NDCP and PUMA (BBC3) are indicated in red font. **D.** List of genes consistently changed in all *NDCP^KD^* samples when compared to scr controls (n=4). **E.** Gene ontology analysis of upregulated genes (FC ≥ 2, p<0.05 by Cuffdiff) identified in *NDCP^KD^* Jurkat cells revealed significant enrichment of MSigDB Hallmark 2020 pathways using Enrichr analysis. **F.** Gene ontology analysis of down-regulated genes (FC≤0.5, p<0.05 by Cuffdiff) identified in *NDCP^KD^* Jurkat cells revealed significant enrichment of MSigDB Hallmark 2020 pathways using Enrichr analysis.

### 2.7 Downregulation of PUMA suppresses cell cycle defects and apoptosis in

***NDCP^KD^* cells**.

Pathway analysis identified PUMA (p53 upregulated modulator of apoptosis; Bcl-2-binding component 3 - *BBC3*) as the most highly and consistently upregulated gene. (**Fig. 6D**). Because PUMA plays a role in both p53-dependent and independent apoptosis, and the G2/M arrest [**12, 13**], we next sought to determine whether its upregulation plays a role in cell cycle defects observed in *NDCP^KD^* Jurkat cells. To address this, we transfected Jurkat cells with either a non-targeting control siRNA (NT), an NDCP siRNA pool combined with NT (NDCP + NT), or an NDCP siRNA pool combined with a PUMA siRNA pool (NDCP + PUMA). We added NT control to experimental samples to maintain a constant amount of siRNA across samples. Consistent with RNA-seq data, PUMA expression was upregulated in response to *NDCP* knockdown, and this effect was suppressed by PUMA siRNA (**Fig. 7A**). *NDCP^KD^* cells progressively lost the ability to proliferate due to G2/M arrest, defects in S-phase entry, and apoptosis (**Fig. 7B-F, Supplementary Fig. 18, 19**). Importantly, PUMA depletion partially suppressed the growth defects, suggesting that its up-regulation contributes to the reduced viability of *NDCP^KD^* cells (**Fig. 7B-F, Supplementary Fig. 18, 19**). The growth rescue was also observed in shRNA-mediated *NDCP^KD^;PUMA^KD^* Jurkat cells with efficient depletion of both genes. (**Fig. 7G-I**). Consistent with DNA damage in *NDCP^KD^* cells occurring before apoptosis, PUMA is upregulated on day 3 (**Fig. 7J**) in response to DNA damage caused by NDCP depletion. These data thus link NDCP to negative regulation of PUMA transcription and identify its upregulation as a contributing event in the death of NDCP-depleted cells.

**Figure 7.**
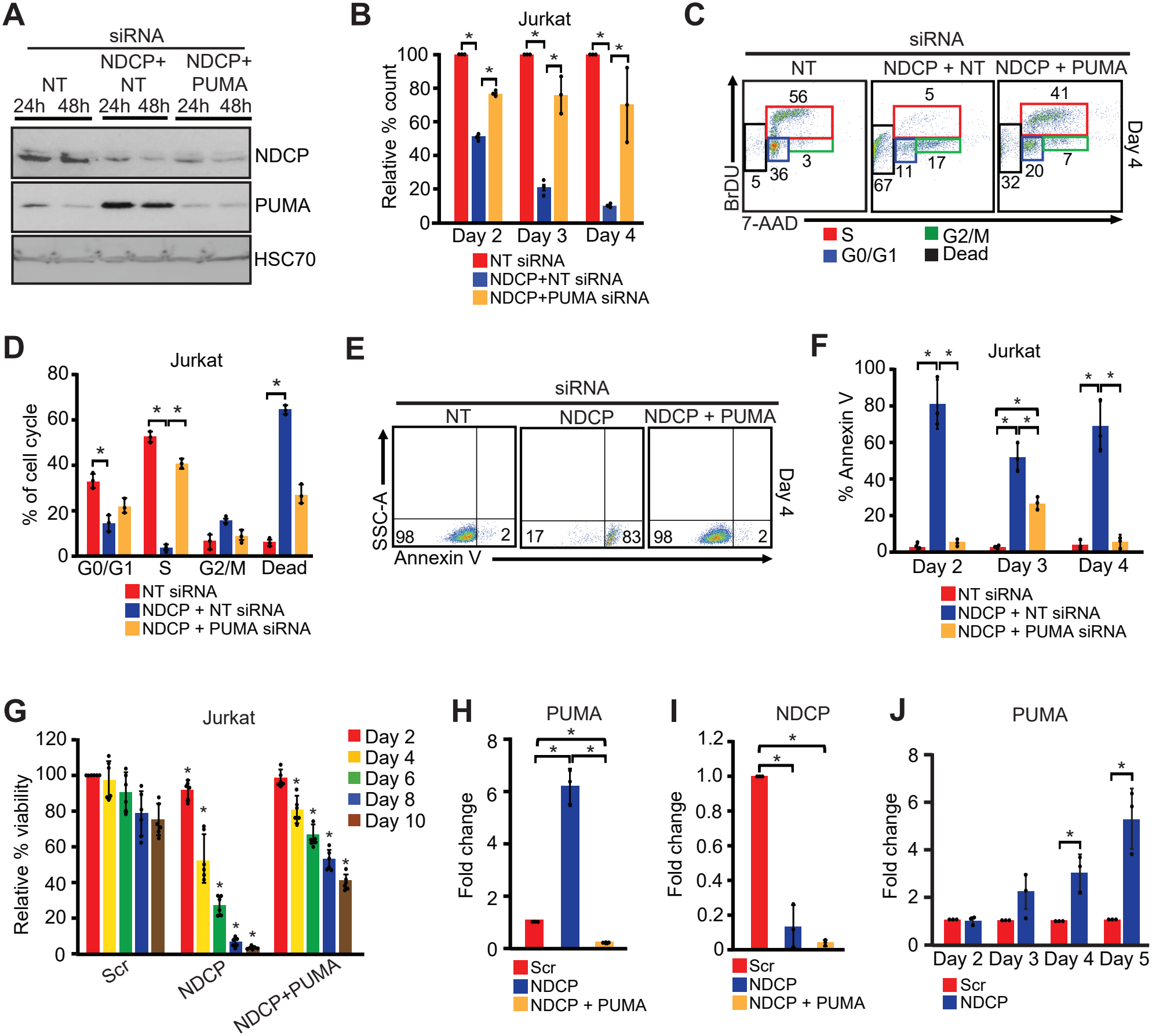
Downregulation of PUMA suppresses cell cycle defects and apoptosis in NDCP-depleted cells. **A.** Immunoblot of NDCP and PUMA expression in Jurkat cells transfected with NT siRNA control, NDCP siRNA pool + NT control, and NDCP siRNA pool + PUMA siRNA pool, analyzed 24 and 48h later. **B.** Average relative viability of Jurkat cells prepared as in (**A**) (n=3). Total cell counts were obtained at the indicated times and normalized to cell counts of the NT control at each time point. **C.** Representative examples of FACS diagrams obtained from cell cycle analysis of Jurkat cells prepared as in (**A**). The indicated percentages of cells in the G0/G1 (blue), S (red), G2/M (green) phases, and dead cells (black) were determined by BrdU incorporation and 7-ADD staining 4 days after transfection. **D.** An average percentage obtained from the cell cycle analysis of samples prepared as in (**A**) (n=3). **E.** Representative examples of FACS diagrams obtained from Annexin V binding analysis of Jurkat cells prepared as in (**A**). The percentages of cells are indicated in diagrams. **F.** An average percentage obtained from Annexin V staining experiments on samples prepared as in (**A**) (n=3). **G.** Cell viability of Jurkat cells transduced with lentivirus expressing shRNA against Scramble (Scr), NDCP, or NDCP and PUMA as determined by FACS at the indicated times. Data are presented as a percentage of viable cells relative to cells expressing scramble shRNA at day 2 (n=5). **H.** *PUMA* expression as determined by qRT-PCR in samples generated as described in (**G**). Data were normalized to *GAPDH* and presented as fold differences relative to Scr control (n=3). **I.** *NDCP* expression by qRT-PCR in samples prepared as in (**G**). Data are normalized to *GAPDH* and presented as fold changes relative to the Scr control sample (n=3). **J.** Timeline of *PUMA* expression quantified by qRT-PCR in samples of Jurkat cells transduced with scramble or NDCP shRNAs. Data are normalized to *GAPDH* and fold change relative to Scr control was determined at indicated time points (n=3).

## 3. Discussion

Here, we characterize a novel lymphoma-associated gene, *NDCP* (*C17orf58*), which encodes a nuclear and secreted protein, and whose depletion induces DNA damage, impairs proliferation, and promotes apoptosis in hematologic cancer cell lines, with PUMA contributing to the phenotype.

Our initial characterization identified a few intriguing clues into NDCP functions. We observed activation markers of DNA double-strand breaks, including CHK2 and H2AX phosphorylation, as the earliest events preceding signs of early apoptosis, such as changes in mitochondrial membrane potential, upon NDCP depletion in malignant T cells.

This process is likely mediated by the DNA damage-associated ATR kinase, which, unlike ATM, becomes phosphorylated and thus likely activated in *NDCP^K^*^D^ cells. ATR typically phosphorylates H2AX in response to replication stress and single-, rather than double-stranded DNA breaks, which activate ATM, but the functional overlap between these major DNA damage kinases has been observed in various settings [**14**]. While activation of ATR, CHK2, and H2AX points to DNA damage response in *NDCP^KD^* cells, we did not observe an increase in p-RPA2-Ser33, a marker of DNA replication stress and ATR kinase activation. We speculate that the gamma-H2AX^high^ / p-RPA2 (Ser33)^low^ phenotype is an indication of replication-associated DNA damage where DSBs occur, but the subsequent signaling - specifically ATR-mediated RPA phosphorylation - is compromised. DNA damage likely drives subsequent PUMA upregulation, G2/M arrest, and apoptosis observed in *NDCP^KD^* malignant T cells.

Rather than directly inhibiting the cell cycle, PUMA typically mediates p53-dependent apoptosis following severe DNA damage by binding to anti-apoptotic BCL-2 proteins to trigger mitochondrial dysfunction [**15**]. The relevance of PUMA in cell death in NDCP-depleted cells is highlighted by our observation that its knockdown in these cells partially rescues cell growth. Indeed, *NDCP^KD^PUMA^KD^* cells continue to proliferate in the short term, albeit more slowly and with a high baseline level of apoptosis. The mechanism by which PUMA downregulation partially rescues cellular proliferation remains unclear. The most likely scenario is that suppression of apoptosis can give cells more time to trigger compensatory mechanisms to replace NDCP functions during cell cycle progression. The loss of PUMA to rescue proliferative defects is not unprecedented. Puma deficiency rescued lethality, testicular atrophy, and stem cell depletion in a mouse model with compromised p53 activities [**16**]. Similarly, Puma depletion prevented apoptosis of progenitor cells, thus rescuing hematopoietic function and preventing bone marrow failure in *mTerc^-/-^* or *Mcl-1^+/-^* mice [**17, 18**]. The timing of cellular and molecular events in NDCP-depleted cells strongly suggests that NDCP’s role in PUMA suppression is likely indirect. This is further supported by the predicted structural features of the NDCP protein. The NTR domain found in NDCP is present in Netrins - proteins involved in neuronal guidance and extracellular matrix remodeling [**11**]. It is also found in tissue inhibitors of metalloproteinases, complement proteins C3-C5, and Wnt signaling inhibitors such as SFRP1-5 [**19**]. None of these proteins acts as a direct transcriptional repressor. Moreover, the NDCP predicted structure is missing several structural features critical for the function of these proteins, such as the laminin and EGF-like modules found in netrins, or a frizzled-like cysteine-rich domain in SFRP proteins, thereby precluding us from classifying NDCP as a member of any of these families [**20**]. Due to NDCP’s presence in the nucleus coupled with an intrinsically disordered structure in the N-terminus of the protein, often present in DNA-binding proteins, we cannot entirely rule out that it may play a role in transcriptional repression. The intrinsically disordered N-terminal part of NDCP is also homologous to the PRK07764 domain present in DNA polymerase III subunits γ and τ, which form the DNA clamp loader essential for high-speed DNA replication in prokaryotes [**21**]. The eukaryotic equivalent is Replication factor C (RFC), which is involved in DNA replication, DNA repair, and checkpoint control [**21**]. Whether NDCP serves as a supportive factor in DNA replication, especially under the heightened replication stress present in cancer cells, remains to be seen.

One of the most critical observations is that NDCP is required for malignant cell proliferation but less so, if at all, for normal T cells. This specificity likely stems from a specific mutational spectrum, dysregulated gene expression, or metabolic reprogramming, resulting in the gain of function of NDCP in cancer cells. Given its upregulation across multiple hematologic malignancies, reduced requirement for normal cell proliferation and mouse development, and predicted druggable structure [**22**], NDCP may be a therapeutic target for lymphoma treatment.

## 4. Material and Methods

### 4.1 Plasmid DNA Constructs

All plasmids were obtained from VectorBuilder. Lentiviral plasmids expressed mCherry or EGFP markers and short hairpin RNAs under the U6 promoter and one of the following sequences:

hC17orf58[shRNA#1] GGACTCCTCCAGCTGCAATAA; hC17orf58[shRNA#2]

CGAAGGTGTCACTTTGTTATT; hC17orf58[shRNA#3] GGCAGATTCAAGGTGCAATT;

Scramble CCTAAGGTTAAGTCGCCCTCG; Luciferase ATGTTTACTACACTCGGATAT;

PUMA GAGGGTCCTGTACAATCTCAT; TRIP13 GCTACTCAACAGACATAATAT;

CARM1 TGCTTTCATCGGCTCCATAAT; GTSE1 GCCAGCTTGGAATTAAATAAT;

CEP55 GCAGCGGGAAGTCTATGTAAA; KIF18B ACGTACAACACCCTCAAATAT;

AURKA TGGCTCTTAAAGTGTTATTTA; AURKB CTACCTCCTCCTTTGTTTAAT;

SKA3 GATTACACAATGGGACTTAAA; TUBA1B AGGAGAGGAATACTAATTATC;

DYNLL1 ACAAGGACTGCAGCCTAAATT MRPL17 CCCAAAGCTGTTTCAAGTACT;

SCD ATCGCCCTCCTTTCCCTTATT; MYBL2 GCTTGGTGTGACCTGAGTAAA;

ZWINT CTCTGGCATCTGTGGATTAAA.

For subcellular localization studies, hC17orf58 [NM_001382359.1 ORF was fused to EGFP and placed under the control of EF1A promoter (pRP-NDCP-EGFP). For overexpression studies, hC17orf58 [NM_001382359.1 was tagged by 3XFLAG/HA on the C-terminus and placed under the control of the EF1A promoter (pRP-NDCP-3XFLAG-HA). We used ORF Stuffer as a control.

For lentiviral overexpression, hC17orf58 [NM_001382359.1 was tagged by 3XFLAG on the C-terminus and placed under the control of EF1A promoter. The construct co-expresses EGFP, separated by the self-cleaving peptide P2A. (pLV-NDCP-3XFLAG-EGFP). The control vector contained no coding sequence (empty vector, pLV-EGFP).

### 4.2 Cell Lines and Culture Conditions

T8ML-1 (PTCL-NOS) cell line was cultured as described previously [**4**]. Jurkat (T-cell acute lymphoblastic leukemia, T-ALL), HH (cutaneous T-cell leukemia/lymphoma), Loucy, MOLT3, MOLT 4, CCRF-CEM (all T-ALL), MOLM-13 (acute myeloid leukemia, AML), K562 (chronic myelogenous leukemia), KU812 (chronic myeloid leukemia, CML), THP-1 (acute monocytic leukemia), Raji (Burkitt’s lymphoma), MDA-MB-453 (breast cancer), HEK293T (human embryonic kidney) were purchased from the American Type Culture Collection. The Lenti-X 293T cells were purchased from Takara Bio. Cells were cultured in RPMI-1640 or DMEM (Invitrogen) supplemented with 10% fetal bovine serum at 37°C in a humidified incubator with 5% CO₂, passaged according to recommendations, and periodically tested for mycoplasma contamination. Normal T cells were obtained from Cytologics (CD3+ Pan T cells, SKU:1305). Cells were cultured in RPMI with 10% FBS and 100 U/ml IL-2 (I2644, Sigma Aldrich) and stimulated for 24h before lentiviral transduction using 0.5 mg/ml anti-CD3 and CD28 antibodies (317302 and 302902, respectively; BioLegend).

### 4.3 Ultrafiltration

Conditioned medium collected from 293T or Jurkat cells was concentrated 50-100-fold using Pierce Protein Concentrator PES columns (88527, Thermo Fisher Scientific, Waltham, MA, USA) and centrifuged at manufacturer-recommended speeds.

### 4.4 Lentiviral Production and Transduction

Lentiviruses were generated using a third-generation packaging system in Lenti-X 293T cells, and lentiviral transductions were performed as described previously [**4**].

Transduction efficiency was determined by measuring mCherry or EGFP by FACS.

### 4.5 Cell viability assays

For shRNA experiments, the growth of lentivirally-transduced cells was monitored by FACS over 2–20 days. The maximum percentage of mCherry- or EGFP-expressing cells was typically observed at 72h post-transduction. In some experiments, all subsequent mCherry data points were normalized to this time point and expressed as a relative percentage of the initial time point. In Jurkat cells, where we achieved more than 99% transduction efficiency, cell growth was evaluated by cell counts and by scoring the percentage of cells in the “Live gate” of FACS diagrams (Forward/Scatter).

### 4.6 MitoTracker staining

MitoTracker Red CMXRos from Invitrogen (M7512) was used to stain live cells as recommended by the manufacturer and were analyzed by FACS.

### 4.7 siRNA-Mediated Gene Silencing

Cells were transfected with siGENOME SMARTpool siRNAs targeting human C17orf58, PUMA, or siGENOME non-targeting SMARTpool siRNA (Dharmacon). Transfections were performed using Lipofectamine RNAiMAX (Thermo Fisher Scientific) according to the manufacturer’s instructions. Cell viability was evaluated over time by quantifying cells within the live gate during flow cytometric analysis and by cell counting using Trypan blue exclusion.

### 4.8 Immunoblotting and antibodies

1-10 million cells were collected and lysed in 200-500 ml of ice-cold RIPA buffer (50 mM Tris-HCl (pH 7.4), 150 mM NaCl, 1 mM EDTA, 1% NP-40, 1% Na-deoxycholate, 0.1% SDS) with the addition of protease inhibitor cocktail and sodium orthovanadate, and samples were homogenized with an electric homogenizer. After 20 min incubation on ice, samples were centrifuged at 13,000 × g for 20 min at 4°C. The supernatant was collected and analyzed on SDS-PAGE followed by immunoblotting and probing with primary antibodies: C17orf58 monoclonal antibody (TA808863, Origene, dilution 1:2000), C17orf58 polyclonal antibody (NBP1-86418, Novus Biologicals, dilution 1:2000), p-RPA2-Ser33 (AP1479, ABclonal, dilution 1:1000), PUMA (A3752, ABclonal, dilution 1:2000), HA.11 Epitope Tag (901502, BioLegend, dilution 1:5000), HSC70 (SC-7298, Santa Cruz, dilution 1:5000), and DNA Damage Antibody Sampler kit (9947, Cell Signaling technology, dilutions 1:1000). HRP-conjugated secondary antibodies used were goat anti-mouse IgG (H+L, 31430, Thermo Fisher) and mouse anti-rabbit IgG (sc-2357, Santa Cruz) in dilutions 1:5000. Relative densitometric values of protein levels were calculated using ImageJ software.

### 4.9 Generation of an Ndcp (1810010H24Rik) Conditional and Conventional Knock-Out mice

Ndcp conditional knockout mice were generated by Applied StemCells (Milpitas, CA, USA) at the 1810010H24Rik mice locus via CRISPR/Cas9-mediated gene editing. Cas 9, gRNA1 CGGGAGATTTCCTAATGGGGAGG (targeting intron 2), gRNA2 TGCATCCCTGTGGCTCTGACTGG (targeting 3’ untranslated region), and two single-stranded DNA oligonucleotides containing a loxP site and homology arms were microinjected into C57BL/6J fertilized eggs. The fertilized eggs were transplanted into pseudo-pregnant mice to obtain F0 generation mice. These mice were mated with wild-type C57BL/6J mice to obtain F1 generation mice (*Ndcp^fl/+^*). The genotypes of the F1-generation mice were determined by PCR and sequencing. To obtain the Ndcp conventional knockout allele (*Ndcp^-^*), the EIIa-Cre (Jax Lab) and *Ndcp^fl/+^* were intercrossed, and the obtained offspring were genotyped using primers P1 (TTCAGAGGAGCAAGCTGTGT), P2 (ACCATGCCTAGCGACACATT), and P3 (AGGGGCACAACAAGCTCTTT) on genomic DNA isolated from the tails. P1/P2 primer combination produces a 240 bp PCR fragment amplified from *Ndcp^+^* allele, a 305 bp PCR fragment from *Ndcp^fl^* allele, and P1/P3 produces ∼355 bp fragment from *Ndcp^-^* allele. To obtain *Ndcp^-/-^* mice, *Ndcp^+/-^* mice were interbred and analyzed by genotyping and immunoblot.

For analysis of hematopoiesis, we used 12-week-old *Ndcp^+/+^* and *Ndcp^-/-^* littermates. Single-cell suspensions were prepared from the thymus and spleen. After removal of red cells, cells were stained with fluorescently conjugated antibodies against CD3, CD4, CD8, B220, or CD11b antibodies and analyzed by FACS as described earlier. All antibodies used in these studies were purchased from eBioscience. Cell counts were obtained by manual counting using a hemocytometer and Trypan Blue staining.

All experimental animal procedures were approved by the Institutional Animal Care and Use Committee (IACUC) at the University of Florida under protocol number 201609589 and complied with all relevant ethical regulations for animal testing and research. All mice were housed in a pathogen-free barrier facility at the UF.

### 4.10 Gene Set Enrichment Analysis and Over-Representation Analysis

Gene set enrichment analysis (GSEA) was performed to identify pathway-level changes following C17orf58 knockdown. All genes were ranked by log2 fold change, and analysis was conducted using the clusterProfiler R package with gene sets from MSigDB (via msigdbr). Significance was determined using normalized enrichment scores (NES) and adjusted p-values. Over-representation analysis (ORA) was performed using Enrichr on the high-confidence 4/4 consensus gene set (consisting of genes consistently changed across all C17orf58-targeting shRNAs). Upregulated and downregulated gene lists were analyzed separately, and significance was evaluated using adjusted p-values and combined enrichment scores.

### 4.11 Statistical Analysis

All quantitative data are presented as mean ± Standard deviation. Data for statistical analysis were checked for normal distribution and statistical significance between two experimental groups was then determined using an unpaired two-tailed t-test with unequal variances (Welch’s t-test). A p-value < 0.05 was considered statistically significant and indicated by (*) in each figure. The number of biological replicates (n) for individual experiments are specified in the corresponding figure legends.

RNA-seq and bioinformatics analyses were performed using the statistical methods implemented in their respective analysis pipelines. Differential gene expression was assessed using Cuffdiff or DESeq2, as indicated in the corresponding figure legends. GSEA was used to identify significantly enriched pathways, with normalized NES, nominal p-values, and false discovery rates (FDR) reported as appropriate. Enrichment analysis of differentially expressed genes was performed using Enrichr.

### 4.12 Data availability

All relevant data are available from the corresponding author upon reasonable request. The RNA-seq data are deposited at the NCBI Gene Expression Omnibus database under accession number GSE343757 and GSE154451 [**23**].

## Acknowledgments

This work was supported by the University of Florida Department of Anatomy and Cell Biology, and NCI-designated Cancer Center at the University of Florida start-up funds and NIH Grant R01GM145745 (R.O.).

