## Supplementary Material and Figures for "NDCP is a novel suppressor of DNA damage and apoptosis in T-cell lymphomas"

Supplementary methods and figures for Koptides Dana et al.

### Supplementary Methods

#### Clinical Samples and Data Sources

To generate Figure 1A and B, we performed RNA-seq analysis of 10 PTCL samples and two normal human purified T cell samples (84200-1.0/13122; 84300-1.0/13083; Precision Medicine). We described data generation and sample sets previously [8]. To generate Figure 1C, we utilized publicly available data sets as follows: human ALCL (SRA accession numbers SRR1522989, SRR1522990, SRR1522992, SRR1522994, SRR1522996, SRR1522997, SRR1522998, SRR1522999, SRR1523000, SRR1523001, SRR1523002, SRR1523003, SRR1523004, SRR1523005, SRR1523006, SRR1523007, SRR1523008, SRR1523009, SRR1523010, SRR1523011, SRR1523012), ATLL—**GSE143986** (SRR10918774, SRR10918775, SRR10918776, SRR10918777, SRR10918778, SRR10918779, SRR10918780, SRR10918781) [20] NKTCL (SRR1648322, SRR1648328, SRR1648327, SRR1648323, SRR1648332, SRR1648329, SRR1648315, SRR1648333, SRR1648324, SRR1648318, SRR1648326, SRR1648330, SRR1648321, SRR1648331, SRR1648325) and TLBL -**GSE109231** (SRR6495843, SRR6495840, SRR6495836, SRR6495842, SRR6495844, SRR6495835, SRR6495837, and SRR6495841 were used. (https://bmccancer.biomedcentral.com/articles/10.1186/s12885-018-4304-y, accessed on 16 April 2018).

#### Analysis of nuclear localization signal *in silico*

The predicted 339 amino acid sequence of C17orf58 was analyzed for the presence of putative nuclear localization signals (NLS) using Novoprolabs tool [13,14].

#### Plasmid Transfection

Plasmid transfections of HEK293T cells and MDA-MB-453 in overexpression studies and for immunofluorescent imaging were performed using Lipofectamine 3000 (Thermo Fisher Scientific) according to the manufacturer’s instructions. Briefly, cells were seeded at 80% density in 60mm dishes and transfected with 8 μg of plasmid along with 10 μl of Lipofectamine. Analysis was performed 24-48 hours later.

#### RNA isolation, RNA-seq Processing, and Differential Expression Analysis

Total RNA from cells was isolated using the TRIzol reagent (Invitrogen) and repurified using an RNAeasy kit (Qiagen). Library generation and sequencing on the Illumina NovaSeq X Plus platform using paired-end 150 bp runs was performed by the UF ICBR NextGen DNA Sequencing core facility. RNA-seq data generated were processed on the University of Florida HiPerGator high-performance computing cluster using a standardized Illumina short-read RNA-seq pipeline. Trimmed reads were aligned to the human reference genome (GRCh38) using TopHat2 (v2.1.2) with corresponding gene annotations (GTF file). Alignment was performed using a Bowtie2 index, with transcriptome mapping enabled to improve splice junction detection. Resulting BAM files were generated for each biological replicate and used for downstream analysis. Differential gene expression analysis was performed using Cuffdiff (v2.2.1). Bias correction was applied using the GRCh38 reference genome. Samples were grouped into C17orf58 knockdown and scramble control conditions, and gene expression was quantified as FPKM. Differential expression values, including log2 fold change and adjusted p-values, were calculated and used for downstream analyses.

#### Real-Time qRT-PCR

Two micrograms of RNA were reverse transcribed using SuperScript III Reverse Transcriptase (Thermo Fisher Scientific) with oligo(dT) primers according to the manufacturer’s instructions. Real-time quantitative PCR (qRT-PCR) was performed using iQ™ SYBR® Green Supermix (Bio-Rad) on a CFX96 Touch™ Real-Time PCR Detection System. Fast PCR cycling conditions were used (95°C for 3 min, followed by 40 cycles of 95°C for 10s and 58–63.5°C for 30s), followed by dissociation curve analysis to verify amplification specificity. All qRT-PCR reactions were performed in duplicate and normalized to the housekeeping gene GAPDH. In parallel, no–reverse transcription controls were amplified to exclude genomic DNA presence. The following primer pairs were used:

C17orf58 (For: GCTGCAATAAGCCGTGTCCAGA; Rev: GCTGCTCCTTAGCAGTCCATCC), PUMA (For: ACGACCTCAACGCACAGTACGA, Rev: CCTAATTGGGCTCCATCTCGGG), GAPDH (For: GGCGTCTTCACCACCATGGAG, Rev: GCCAGGGGTGCTAAGCAGTTGGTG).

#### Flow Cytometry, BrdU Incorporation, Cell Cycle, and Apoptosis Assays

All flow-cytometric analyses were performed using a BD Accuri C6 Plus Flow Cytometer (BD Biosciences), and data were analyzed using FlowJo software (BD Biosciences).

For shRNA and overexpression experiments, the growth of cells transduced with lentiviral constructs or transfected with plasmids was monitored by flow cytometry over time.

In competitive growth assays, subsequent fluorescent data points were normalized to the peak time point and expressed as a relative percentage of the initial fluorescent population.

Where transduction efficiencies exceeded 95%, cell growth was additionally evaluated by Trypan blue exclusion and manual cell counting at defined time points. Viability was also assessed by quantifying the percentage of cells within the live gate during flow cytometric analysis and normalized to control samples.

For BrdU incorporation assays, cells were incubated with 0.01 mM BrdU for 60 min before harvest. Incorporated BrdU was detected using an APC-conjugated anti-BrdU antibody (BD Biosciences) according to the manufacturer’s instructions. For cell cycle analysis, DNA content was assessed using 7-aminoactinomycin D (7-AAD) staining and analyzed by flow cytometry.

Apoptosis was evaluated by staining cells with FITC-conjugated Annexin V (eBioscience) according to the manufacturer’s recommendations and quantified by flow cytometry.

#### Pathways analysis

Gene set enrichment analysis (GSEA) was performed to identify pathway-level changes following C17orf58 knockdown. All genes were ranked by log2 fold change, and analysis was conducted using the clusterProfiler R package with gene sets from MSigDB (via msigdbr). Significance was determined using normalized enrichment scores (NES) and adjusted p-values. Over-representation analysis (ORA) was performed using Enrichr on the high-confidence 4/4 consensus gene set (consisting of genes consistently changed across all C17orf58-targeting shRNAs). Upregulated and downregulated gene lists were analyzed separately, and significance was evaluated using adjusted p-values and combined enrichment scores.

#### Intracellular Localization, Immunofluorescent Analysis, and Confocal Microscopy

HEK293T cells and MDA-MB-453 cells transfected with ORFStuffer or NDCP-3XFLAG-HA fusion plasmid were grown on a microscope cover glass (Fisher Scientific, Pittsburgh, PA) in a 24-well plate. Cells were fixed with 1% formaldehyde (Fisher Scientific) in PBS for 10 min and stained with and Concanavalin A CF594 (29017, Biotium), followed by permeabilization with 0.5% Triton/PBS for 14 min on ice and then incubated for an hour at RT with primary antibodies (primary mouse monoclonal NDCP or monoclonal HA -as in immunoblotting, dilution 1:500) followed by wash with PBS and visualization with highly cross-absorbed secondary antibody conjugated with Alexa Fluor 488 (Invitrogen, 1:2000). Cells were stained with Hoechst 33342 (Sigma) for DNA visualization and mounted on slides (Thermo Fisher Scientific) with Fluoromount G (Southern Biotech). Cells transfected with NDCP/EGFP fusion protein were simply stained with Concanavalin A and Hoechst dyes before mounting. Images were analyzed using Leica TCS SP5 confocal microscope.

| Gene | 1 | 2 | 3 | 4 | 5 | 6 | 7 | 8 | 9 | 10 | up |
|---|---|---|---|---|---|---|---|---|---|---|---|
| UBE2C | 88.4 | 26.6 | 31.5 | 10.9 | 28.4 | 12.8 | 115.4 | 90.8 | 32.5 | 40.2 | 10 |
| KIF18B | 69.5 | 23.9 | 47.3 | 18.2 | 37.6 | 32.3 | 167.2 | 162.1 | 20.5 | 50.2 | 10 |
| ESPL1 | 68.4 | 16.4 | 27.1 | 12.8 | 15.9 | 12.2 | 60.1 | 72.7 | 9.0 | 26.5 | 10 |
| CDC20 | 61.0 | 29.6 | 26.9 | 9.4 | 18.4 | 10.3 | 81.4 | 72.9 | 28.0 | 36.6 | 10 |
| BIRC5 | 50.9 | 16.0 | 21.4 | 8.6 | 22.9 | 8.3 | 58.6 | 61.4 | 29.0 | 32.1 | 10 |
| CEP55 | 50.2 | 10.4 | 21.0 | 12.1 | 20.0 | 4.6 | 24.7 | 39.6 | 21.4 | 38.1 | 10 |
| HJURP | 45.1 | 16.4 | 28.7 | 8.7 | 26.2 | 10.5 | 41.8 | 56.9 | 18.6 | 29.6 | 10 |
| TOP2A | 43.1 | 8.1 | 18.7 | 8.3 | 23.4 | 7.8 | 22.7 | 53.7 | 17.5 | 21.0 | 10 |
| GTSE1 | 38.4 | 13.7 | 26.7 | 11.0 | 21.4 | 11.1 | 86.2 | 86.3 | 17.9 | 29.5 | 10 |
| BUB1B | 38.2 | 15.7 | 28.5 | 13.1 | 21.8 | 7.3 | 34.5 | 40.5 | 11.5 | 21.0 | 10 |
| IGFBP4 | 36.5 | 29.5 | 14.8 | 138.1 | 68.8 | 16.6 | 11.6 | 7.5 | 79.9 | 10.3 | 10 |
| TTK | 36.2 | 8.6 | 19.0 | 5.3 | 15.0 | 9.3 | 25.3 | 44.1 | 16.8 | 19.0 | 10 |
| SKA3 | 36.1 | 10.7 | 21.4 | 5.7 | 16.1 | 6.9 | 41.1 | 67.5 | 14.2 | 26.6 | 10 |
| AURKB | 35.9 | 22.3 | 21.2 | 8.8 | 15.6 | 7.5 | 38.4 | 46.5 | 18.3 | 25.5 | 10 |
| CDCA5 | 31.1 | 12.2 | 18.5 | 8.1 | 14.1 | 6.2 | 64.9 | 70.1 | 21.2 | 38.4 | 10 |
| C16orf59- | 28.1 | 13.2 | 13.0 | 8.3 | 10.7 | 7.0 | 48.1 | 50.3 | 12.7 | 21.2 | 10 |
| CDCA8 | 27.5 | 10.8 | 15.1 | 4.0 | 10.7 | 6.9 | 30.6 | 34.5 | 14.6 | 22.3 | 10 |
| TICRR | 26.9 | 12.0 | 28.0 | 7.3 | 17.0 | 9.9 | 51.2 | 66.3 | 8.1 | 33.9 | 10 |
| PLK1 | 26.2 | 14.9 | 13.4 | 6.0 | 14.0 | 5.3 | 23.4 | 29.9 | 12.0 | 18.6 | 10 |
| TYMS | 26.1 | 6.2 | 9.6 | 3.7 | 5.0 | 4.5 | 8.9 | 22.1 | 10.1 | 21.5 | 10 |
| CCNB1 | 24.7 | 16.2 | 22.6 | 7.4 | 26.7 | 5.6 | 49.9 | 48.2 | 19.0 | 19.3 | 10 |
| CDC6 | 23.8 | 11.2 | 27.7 | 9.4 | 13.7 | 6.4 | 35.8 | 28.7 | 10.0 | 20.2 | 10 |
| DSCC1 | 23.6 | 14.0 | 17.6 | 6.4 | 14.3 | 10.2 | 35.8 | 32.0 | 15.9 | 29.6 | 10 |
| GINS1 | 22.4 | 11.5 | 24.8 | 10.4 | 18.6 | 3.6 | 41.3 | 34.6 | 15.8 | 20.5 | 10 |
| CENPI | 22.2 | 6.8 | 17.3 | 6.3 | 14.3 | 6.7 | 14.8 | 89.1 | 6.6 | 17.1 | 10 |
| NCAPG | 22.2 | 7.6 | 15.2 | 4.7 | 12.2 | 3.8 | 14.6 | 36.9 | 8.6 | 17.7 | 10 |
| NUF2 | 18.8 | 6.0 | 9.3 | 3.9 | 9.6 | 3.1 | 16.5 | 21.0 | 7.4 | 9.1 | 10 |
| RMI2 | 18.8 | 12.1 | 10.3 | 9.9 | 10.8 | 14.1 | 38.1 | 38.7 | 13.7 | 16.6 | 10 |
| ZWINT | 17.6 | 7.7 | 10.9 | 3.6 | 8.0 | 4.2 | 23.1 | 35.8 | 9.1 | 13.2 | 10 |
| SPC24 | 14.8 | 8.0 | 9.4 | 4.3 | 9.2 | 3.6 | 30.8 | 30.8 | 12.5 | 13.6 | 10 |
| CCNA2 | 14.0 | 4.5 | 11.1 | 2.4 | 6.6 | 2.2 | 18.1 | 48.7 | 8.0 | 14.4 | 10 |
| CIT | 12.8 | 4.2 | 8.8 | 3.4 | 9.0 | 7.2 | 9.8 | 17.9 | 4.3 | 13.0 | 10 |
| FABP5 | 12.4 | 8.0 | 16.2 | 9.8 | 9.5 | 3.6 | 33.1 | 27.5 | 19.8 | 5.1 | 10 |
| CCND1 | 12.3 | 13.0 | 36.0 | 19.8 | 34.1 | 6.5 | 2.9 | 3.2 | 28.4 | 10.8 | 10 |
| TRAIP | 12.0 | 5.3 | 5.8 | 2.5 | 4.3 | 3.7 | 19.7 | 30.7 | 5.3 | 6.9 | 10 |
| TUBA1B | 8.1 | 3.8 | 4.8 | 3.9 | 5.0 | 2.8 | 10.9 | 15.0 | 5.9 | 6.5 | 10 |
| STMN1 | 7.9 | 4.5 | 3.6 | 2.0 | 3.5 | 3.0 | 8.6 | 13.5 | 4.2 | 5.0 | 10 |
| TUBB | 7.7 | 3.7 | 4.0 | 2.6 | 3.9 | 3.0 | 8.1 | 11.3 | 5.2 | 6.2 | 10 |
| TIMELESS | 6.1 | 3.8 | 3.9 | 2.4 | 3.2 | 3.4 | 8.5 | 7.6 | 2.0 | 5.5 | 10 |
| POLE2 | 5.6 | 5.5 | 6.6 | 3.5 | 5.1 | 5.7 | 4.8 | 10.3 | 4.1 | 8.7 | 10 |
| NFKB2 | 4.4 | 3.3 | 2.0 | 3.0 | 2.1 | 2.3 | 4.9 | 3.1 | 2.7 | 3.0 | 10 |
| YWHAE | 4.1 | 3.3 | 4.3 | 3.0 | 3.3 | 2.5 | 8.8 | 2.4 | 4.8 | 3.3 | 10 |
| EXOSC4 | 3.7 | 3.8 | 3.5 | 3.3 | 3.5 | 2.7 | 18.8 | 6.0 | 6.3 | 2.9 | 10 |
| MRPL27 | 2.9 | 2.9 | 2.1 | 2.3 | 2.3 | 2.0 | 4.5 | 2.8 | 3.0 | 1.9 | 10 |
| METTL1 | 2.0 | 1.8 | 3.3 | 3.3 | 2.4 | 3.4 | 5.4 | 2.1 | 3.1 | 2.6 | 10 |
| AK4 | 0.0 | 30.6 | 179.7 | 281.4 | 92.4 | 23.4 | 520.4 | 236.5 | 61.9 | 89.4 | 9 |
| RRM2 | 46.4 | 10.6 | 26.6 | 7.8 | 13.3 | 0.0 | 20.8 | 79.4 | 15.0 | 29.9 | 9 |
| KIF4A | 41.8 | 12.9 | 27.1 | 9.8 | 20.6 | 0.0 | 37.0 | 81.9 | 16.7 | 31.0 | 9 |
| ANLN | 37.2 | 7.4 | 24.5 | 6.9 | 19.5 | 0.0 | 33.1 | 38.0 | 20.2 | 20.1 | 9 |
| AURKA | 31.7 | 14.1 | 25.5 | 8.3 | 19.3 | 0.0 | 33.1 | 41.6 | 19.3 | 19.0 | 9 |
| CDC45 | 28.8 | 10.7 | 15.5 | 19.9 | 10.1 | 0.0 | 93.1 | 44.9 | 13.1 | 23.1 | 9 |
| SKA1 | 27.0 | 7.7 | 16.0 | 4.3 | 10.0 | 0.0 | 23.1 | 35.1 | 11.4 | 29.9 | 9 |
| BUB1 | 25.0 | 8.7 | 25.5 | 5.7 | 13.2 | 0.0 | 23.4 | 31.2 | 9.0 | 17.4 | 9 |
| NCAPH | 24.2 | 7.2 | 12.7 | 4.5 | 7.4 | 0.0 | 18.9 | 34.0 | 10.8 | 17.7 | 9 |
| TPX2 | 21.8 | 10.3 | 16.8 | 5.6 | 12.6 | 0.0 | 32.4 | 42.6 | 9.4 | 18.7 | 9 |
| KIF11 | 20.1 | 6.7 | 12.4 | 0.0 | 9.0 | 3.6 | 11.7 | 29.7 | 7.3 | 15.0 | 9 |
| MYBL2 | 19.5 | 31.2 | 28.5 | 5.8 | 10.8 | 0.0 | 72.9 | 74.0 | 16.4 | 32.1 | 9 |
| SCD | 19.2 | 14.1 | 9.2 | 5.8 | 6.2 | 0.0 | 6.7 | 25.4 | 8.7 | 6.3 | 9 |
| EZH2 | 18.7 | 2.5 | 3.2 | 2.1 | 2.8 | 0.0 | 3.4 | 7.4 | 2.6 | 5.3 | 9 |
| CENPA | 18.1 | 9.0 | 18.8 | 5.2 | 11.8 | 0.0 | 31.4 | 48.6 | 15.9 | 17.5 | 9 |
| PKMYT1 | 16.9 | 9.7 | 10.8 | 0.0 | 7.4 | 6.7 | 61.0 | 46.6 | 10.7 | 14.1 | 9 |
| UBE2T | 15.1 | 5.8 | 8.9 | 3.3 | 9.2 | 0.0 | 38.4 | 28.2 | 8.0 | 8.0 | 9 |
| CENPW | 14.9 | 9.5 | 13.2 | 6.1 | 9.7 | 0.0 | 81.0 | 40.6 | 11.9 | 10.0 | 9 |
| EBF1 | 14.3 | 51.3 | 22.3 | 96.7 | 15.2 | 11.4 | 48.6 | 0.0 | 18.1 | 12.3 | 9 |
| GINS2 | 12.1 | 10.3 | 8.9 | 0.0 | 6.4 | 8.8 | 33.7 | 22.4 | 10.9 | 12.8 | 9 |
| TUBG1 | 10.8 | 4.2 | 4.9 | 3.6 | 6.1 | 0.0 | 20.7 | 13.7 | 5.2 | 5.8 | 9 |
| RAD51 | 10.2 | 6.4 | 8.9 | 0.0 | 5.4 | 3.0 | 15.5 | 19.3 | 6.6 | 11.7 | 9 |
| TRIP13 | 10.2 | 4.6 | 9.3 | 3.1 | 10.5 | 0.0 | 17.5 | 16.3 | 6.1 | 8.3 | 9 |
| KIF18A | 10.1 | 3.5 | 8.5 | 3.3 | 7.0 | 0.0 | 10.7 | 23.3 | 5.7 | 11.3 | 9 |
| MCM2 | 9.1 | 3.6 | 4.3 | 0.0 | 2.8 | 4.1 | 18.6 | 15.1 | 3.8 | 9.2 | 9 |
| FEN1 | 8.8 | 5.2 | 6.1 | 2.7 | 4.0 | 0.0 | 13.1 | 17.3 | 5.8 | 8.6 | 9 |
| MCM4 | 8.7 | 3.2 | 5.1 | 0.0 | 2.9 | 5.8 | 8.4 | 11.5 | 4.3 | 9.6 | 9 |
| NDC80 | 8.2 | 3.7 | 5.6 | 2.2 | 3.8 | 0.0 | 3.6 | 11.1 | 4.3 | 9.9 | 9 |
| RACGAP1 | 7.6 | 2.8 | 5.5 | 3.0 | 4.7 | 0.0 | 5.3 | 15.3 | 4.2 | 6.3 | 9 |
| OIP5 | 7.4 | 4.5 | 8.1 | 0.0 | 7.1 | 3.8 | 27.8 | 14.3 | 5.2 | 10.1 | 9 |
| WARS | 7.3 | 4.8 | 22.7 | 7.1 | 12.9 | 0.0 | 3.2 | 8.3 | 12.2 | 5.6 | 9 |
| DHFR | 6.9 | 3.3 | 3.6 | 0.0 | 6.1 | 3.1 | 5.9 | 8.0 | 3.5 | 6.3 | 9 |
| GINS4 | 4.9 | 2.9 | 3.7 | 2.3 | 3.0 | 0.0 | 11.1 | 10.2 | 3.2 | 6.9 | 9 |
| C17orf58 | 4.6 | 4.4 | 8.2 | 24.0 | 5.2 | 0.0 | 10.7 | 3.2 | 9.2 | 10.7 | 9 |
| VDAC1 | 3.8 | 1.9 | 3.3 | 2.3 | 3.1 | 0.0 | 5.3 | 3.1 | 3.8 | 3.0 | 9 |
| TXN | 3.5 | 3.3 | 7.2 | 10.1 | 3.1 | 0.0 | 10.9 | 2.8 | 5.2 | 1.8 | 9 |
| MFAP1 | 3.0 | 3.0 | 2.9 | 2.3 | 2.9 | 0.0 | 3.0 | 3.2 | 3.7 | 3.8 | 9 |
| MRPL12 | 3.0 | 2.6 | 2.4 | 1.9 | 2.1 | 0.0 | 14.9 | 4.1 | 3.7 | 2.6 | 9 |
| DOLK | 3.0 | 3.5 | 2.7 | 3.9 | 3.2 | 0.0 | 3.8 | 5.6 | 4.7 | 4.4 | 9 |
| GAPDH | 2.9 | 2.2 | 2.3 | 1.9 | 1.9 | 0.0 | 9.2 | 4.6 | 3.6 | 2.2 | 9 |
| SNRNP25 | 2.9 | 4.7 | 3.0 | 0.0 | 2.3 | 3.2 | 9.2 | 8.2 | 4.7 | 3.3 | 9 |
| DYNLL1 | 2.9 | 2.8 | 2.7 | 2.9 | 3.0 | 0.0 | 5.0 | 3.4 | 4.2 | 2.7 | 9 |
| AHCY | 2.7 | 2.2 | 2.7 | 2.7 | 2.3 | 0.0 | 14.1 | 3.9 | 3.1 | 3.0 | 9 |
| UTP11 | 2.6 | 2.2 | 2.8 | 2.1 | 2.5 | 0.0 | 3.6 | 2.5 | 3.1 | 2.7 | 9 |
| PSMB5 | 2.6 | 3.2 | 3.7 | 3.3 | 3.4 | 0.0 | 10.6 | 3.9 | 4.6 | 2.6 | 9 |
| MANF | 2.5 | 2.3 | 5.1 | 2.4 | 2.9 | 0.0 | 4.7 | 3.9 | 3.0 | 2.4 | 9 |
| ATP6V0D1 | 2.4 | 2.5 | 2.5 | 2.3 | 2.2 | 0.0 | 2.3 | 2.9 | 3.1 | 2.2 | 9 |
| CARM1 | 2.2 | 0.0 | 1.8 | 2.3 | 2.0 | 2.3 | 6.7 | 3.8 | 1.9 | 1.9 | 9 |
| PSMA4 | 2.1 | 2.3 | 2.7 | 1.7 | 2.5 | 0.0 | 3.6 | 2.0 | 2.7 | 1.9 | 9 |
| RCC1 | 2.1 | 1.8 | 2.0 | 0.0 | 2.1 | 2.0 | 6.1 | 3.3 | 1.9 | 2.1 | 9 |
| ATP6V0B | 2.0 | 1.9 | 2.6 | 2.6 | 2.0 | 1.9 | 3.5 | 2.0 | 3.0 | 0.0 | 9 |

FC
0 >5

**Supplementary Figure 1. Genes recurrently overexpressed in primary PTCLs - “PTCL Overexpressed signature” .**

Heat map of 96 genes overexpressed in PTCLs (ALCL 1-5; PTCL-NOS 6-10) as determined by RNA-seq analysis. Data are presented as a fold change (FC) relative to the average of normal T cells ($\geq$ 2-fold change and a $p<0.05$; $n=4$).

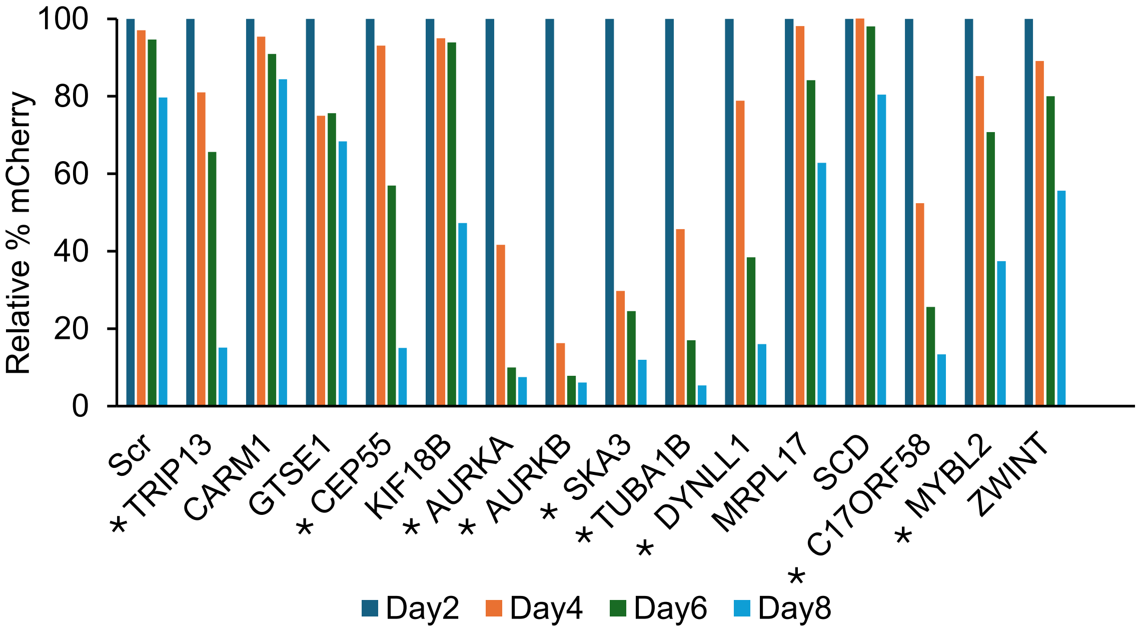


**Supplementary Figure 2. A depletion of a subset of genes selected from “PTCL Overexpressed signature” inhibits the proliferation of the PTCL-NOS cell line T8ML-1.**
Cells were transduced with lentiviruses expressing shRNA against the indicated genes (x-axis) and co-expressing mCherry. The percentage of mCherry-positive cells was measured at the indicated time points during continuous culture. Data are presented as relative percentages (Relative % of mCherry+) normalized to the values obtained at the first measurement for each sample. Scramble shRNA (Scr) served as a control. A representative example of a loss-of-function screen is shown, and genes likely required for proliferation are indicated by *.

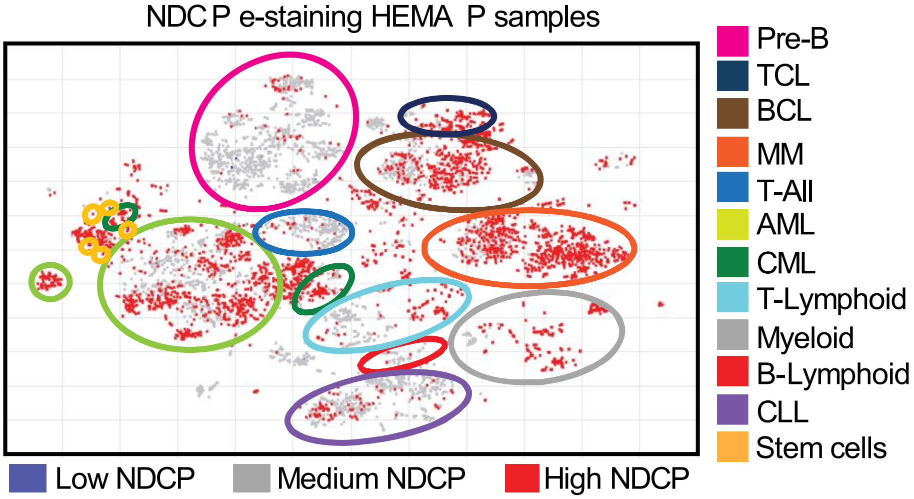


**Supplementary Figure 3. C17orf58 is overexpressed in hematologic malignancies.**
*C17orf58* (NDCP) expression in the indicated human hematologic malignancies and normal hematopoietic stem cells. The transcriptome data for NDCP are projected in 2D by t-SNE, with each dot representing one sample in the HEMAP database [**7**]. Red dots indicate high expression, grey dots medium expression, and blue dots low expression. Different-colored ovals indicate the annotated disease types.

### Gene C17orf58

**Q2M2W7 · CQ058_HUMAN Protein UPF0450 protein C17orf58**

MTARAFWLLCLIVGSSPEAPVAERKTSPPHSRKPDSRGCPSAEETPG
PRAQPLLEAPQRPRAAEVAPAARAWPDPRRRKPPPPADNQASFREAA
RAPAGPPGPRLAQAENRASPRREPASEDAPRRARSRALRFPAARPPA
LATEGSAGHAHPNRPRAAALAPGPAPAPPPRFSLSFGLSPPQRDAEP
GAEPCARACRSDLDEREAFCESEFAVNGIVHDVDVLGAGIRLVTLLV
DRDGLYKMNRLYLTPDGFFFRVHMLALDSSSCNKPCPEFKPGSRYIV
MGHIYHKRRQLPTALLQVLRGRLRPGDGLLRSSSSYVKRFNRKREGQ
IQGAIHTQCI

**Length** 339  **Mass (Da)** 36,985

**Supplementary Figure 4. Human NDCP encodes a predicted protein of 339 amino acids with a molecular weight of ~37 kDa.**
https://www.uniprot.org/uniprotkb/Q2M2W7/entry.
Amino acids indicating a predicted signal peptide are shown in green (1-17). A putative nuclear localization signal (69 -139, orange) was identified using the Novoprolabs tool. Netrin-like domain (188-317) is indicated in blue. Sequence homologous to domain PRK07764 (DNA polymerase III subunits gamma and tau) is underlined (14-205; https://www.ncbi.nlm.nih.gov/protein/NP_001369288.1).

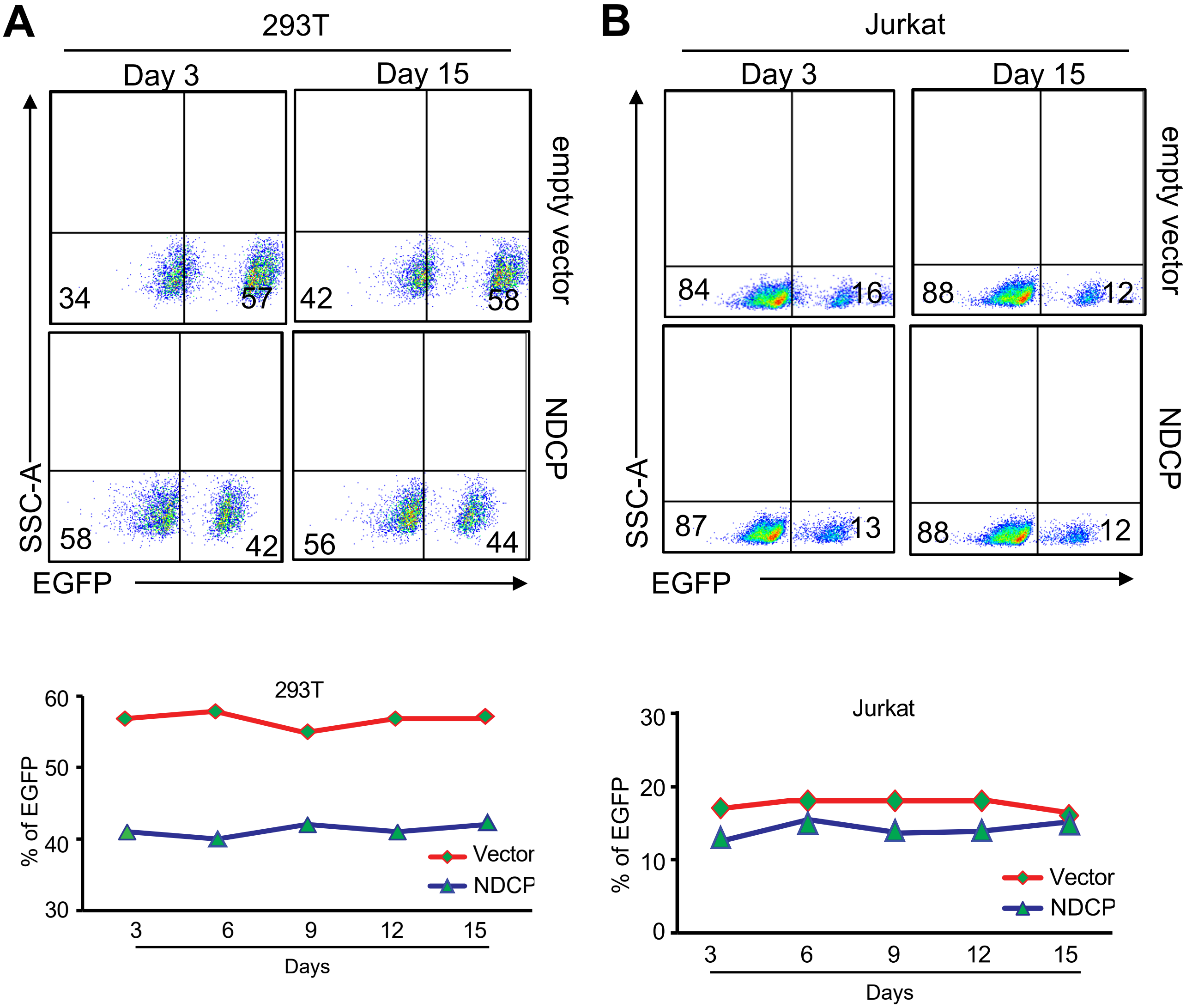



**Supplementary Figure 5. NDCP overexpression does not affect the proliferation of 293T or Jurkat cells.**
Representative examples of FACS diagrams of EGFP expression (upper panels) and values (bottom panels) as obtained at different timepoints. Data were obtained from continuously cultured unselected 293T **(A)** or Jurkat (**B**) cells transduced with lentiviruses expressing either vector or NDCP-3xFLAG and co-expressing EGFP. Time after transduction is indicated.
No significant selection for or against cells expressing the NDCP protein was observed. Experiments were repeated twice, with similar results.

293T

vector

NDCP-EGFP

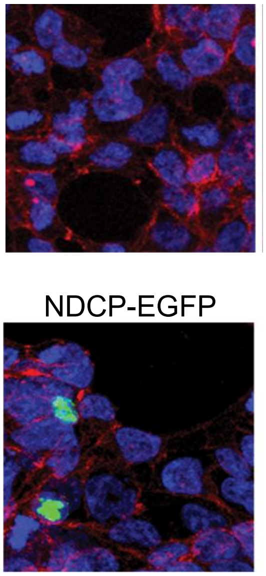

**NDCP-EGFP**

**Hoechst/ ConA**

**Supplementary Figure 6. NDCP-EGFP exhibits nuclear localization in 293T cells.**
Representative confocal microscopy images of 293T cells transfected with either vector or NDCP-EGFP fusion protein at low transfection efficiency. NDCP-EGFP (green), nuclei (blue, Hoechst), cell membranes (red, Concanavalin A).

**A**

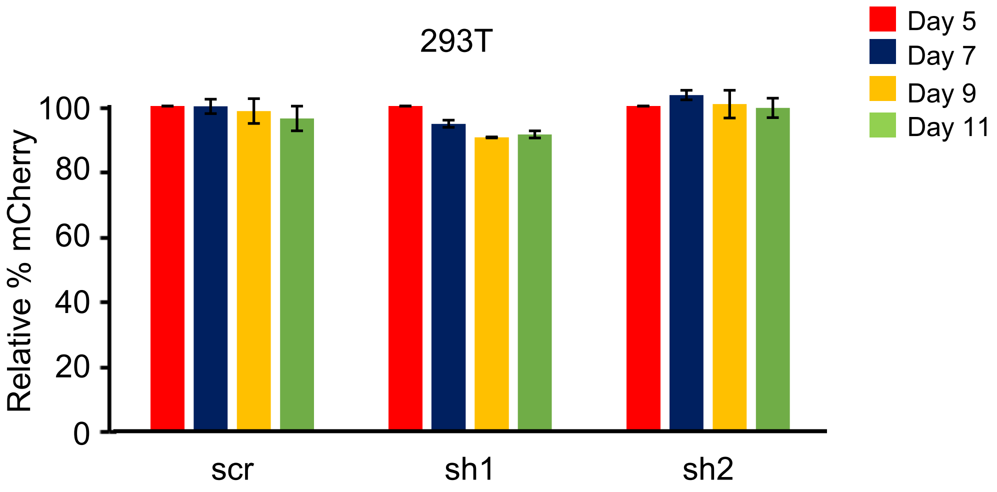


**B**

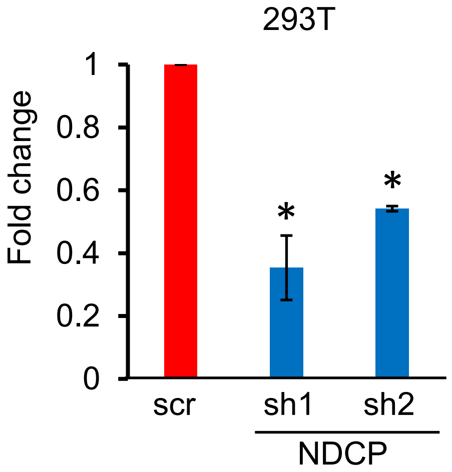


**Supplementary Figure 7. NDCP knockdown does not affect the growth of HEK293T cells.**

A. An average relative percentage of mCherry expressing human kidney embryonic cells HEK293T (293T) transduced with lentiviruses encoding scramble shRNA (scr, control), NDCP sh1, or NDCP sh2 RNA and co-expressing mCherry at the indicated times upon continuous culturing of cells as measured by FACS. The obtained percentages were normalized to the raw value at day 5 within each condition (n=3).

B. NDCP expression by Real-time qRT-PCR in samples generated in (**A**), normalized to GAPDH. Data are normalized to the levels in the control sample and presented as fold differences (n=3).

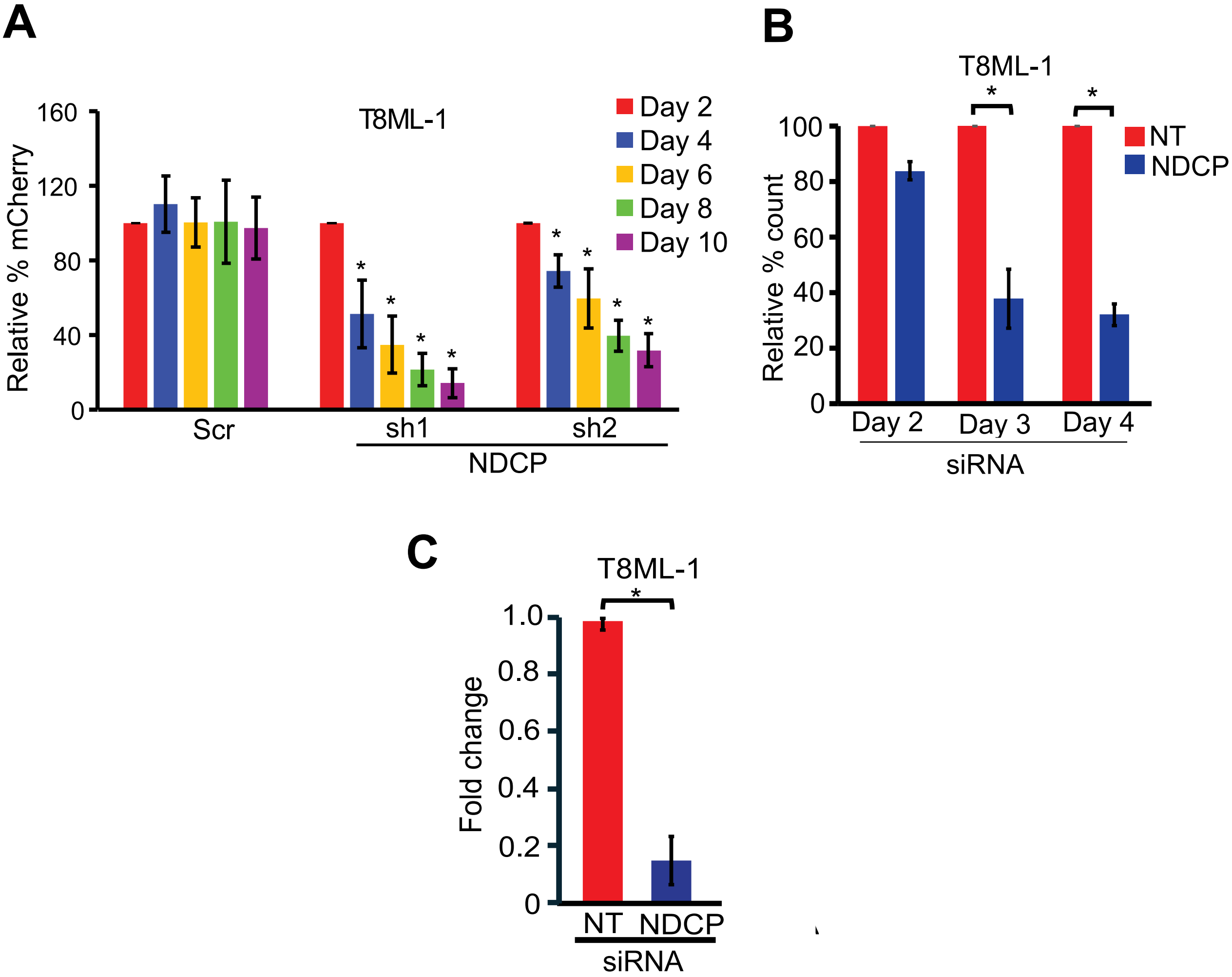


**Supplementary Figure 8. NDCP depletion inhibits the proliferation of T8ML-1 cells.**

A. An average relative percentage of mCherry expressing T8ML-1 cells transduced with lentiviruses encoding scramble shRNA *(S*cr, control), NDCP sh1, or NDCP sh2 RNA and co-expressing mCherry at the indicated times upon continuous culturing of cells. The data were obtained by FACS, and the percentages were normalized to the first time point in each condition (n=4).

B. An average relative viability of T8ML-1 cells transfected either with a non-targeting control (NT) or siRNA pool targeting NDCP. Cell counts were obtained at the indicated times and normalized to cell counts of the NT control at each time point (n=3).

C. NDCP expression by qRT-PCR in samples generated in (**B**) (n=3), normalized to GAPDH. Data are normalized to the levels in the control sample and presented as fold differences.

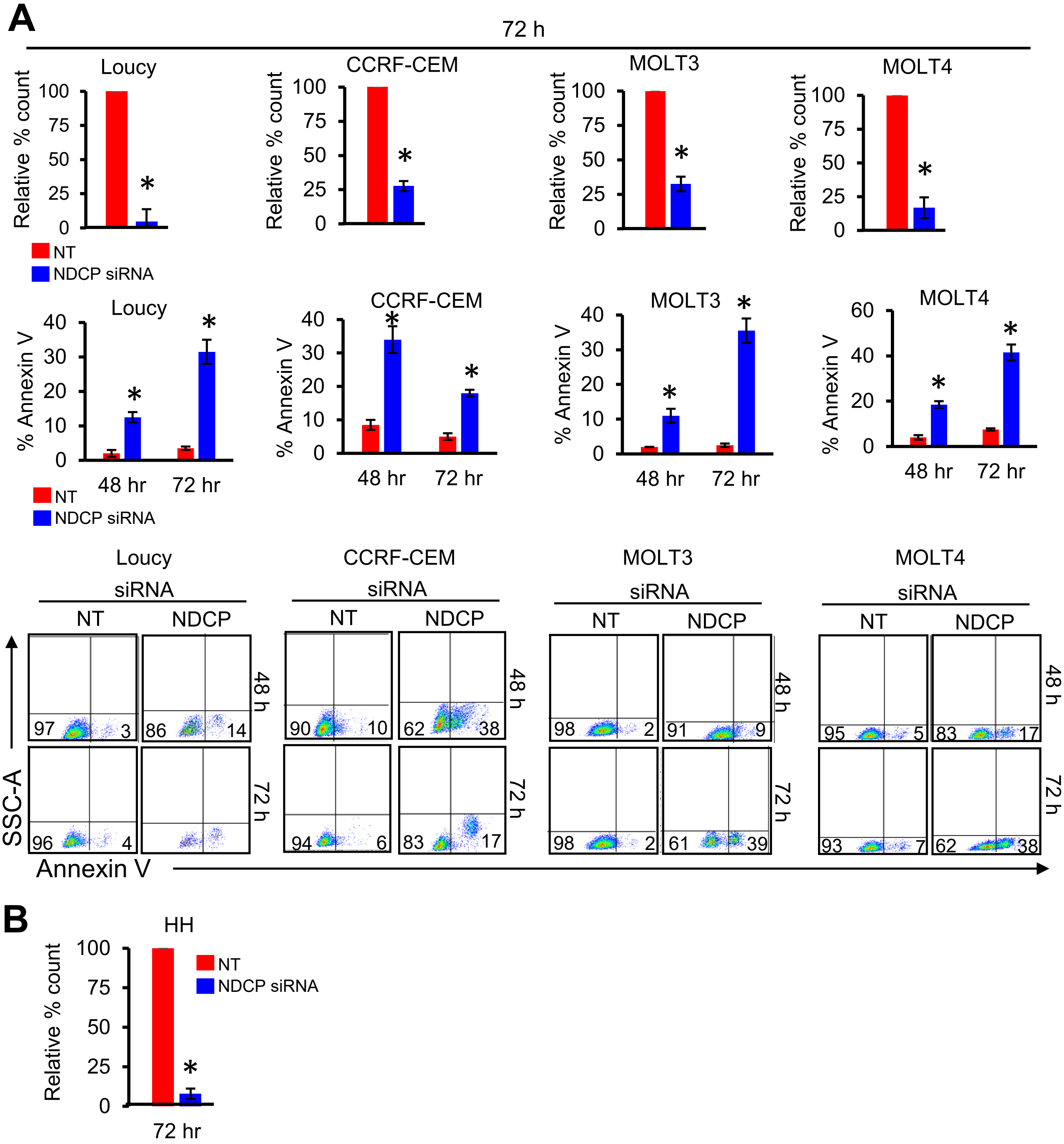


**Supplementary Figure 9. NDCP depletion inhibits the proliferation of T-cell leukemia and lymphoma cell lines.**

A. An average relative viability, percentage of Annexin V positive cells, and representative examples of FACS diagrams obtained on indicated T-cell acute lymphoblastic leukemia cell lines transfected either with a non-targeting control (NT) or siRNA pool targeting NDCP at the indicated time points. Cell counts were normalized to the NT control at each time point. (n=2 per each cell line, upper pannels).

B. An average relative viability of HH cells (cutaneous T-cell leukemia/lymphoma cell line) transfected and analyzed as described in part **A** (n=2).

**A**

```
FEATURES             Location/Qualifiers
     source          1..306
                     /organism="Mus musculus"
                     /strain="C57BL/6"
                     /db_xref="taxon:10090"
                     /chromosome="11"
                     /map="11 70.1 cM"
     Protein         1..306
                     /product="UPF0450 protein C17orf58 homolog isoform 1
                     precursor"
                     /note="UPF0450 protein C17orf58 homolog"
                     /calculated_mol_wt=31366
     sig_peptide     1..22
                     /inference="COORDINATES: ab initio prediction:SignalP:6.0"
                     /calculated_mol_wt=2398
     Region          18..160
                     /region_name="Disordered.
                     /evidence=ECO:0000256|SAM:MobiDB-lite"
                     /note="propagated from UniProtKB/Swiss-Prot (Q08AU9.2)"
     Region          <27..167
                     /region_name="PHA03247"
                     /note="large tegument protein UL36; Provisional"
                     /db_xref="CDD:223021"
     Region          154..284
                     /region_name="NTR_like"
                     /note="NTR_like domain; a beta barrel with an
                     oligosaccharide/oligonucleotide-binding fold found in
                     netrins, complement proteins, tissue inhibitors of
                     metalloproteases (TIMP), and procollagen C-proteinase
                     enhancers (PCOLCE), amongst others. In netrins, the...;
                     cl02512"
                     /db_xref="CDD:470599"
     CDS             1..306
                     /gene="1810010H24Rik"
                     /coded_by="NM_001163473.2:26..946"
                     /note="isoform 1 precursor is encoded by transcript
                     variant 1"
                     /db_xref="CCDS:CCDS83916.1"
                     /db_xref="GeneID:69066"
                     /db_xref="MGI:MGI:1916316"
ORIGIN
        1 mtaralwllc livgwspeap vaerkappph rkpdsretpg praqplpefs rrpraayagp
       61 rawpdprrrk tappadnrag frdavhapaa lpgprlaqae nrasppedsp rralsravrp
      121 pgaraaspah pnrpraaaqp sgtpqalspe drepetqsca racsadadew eaycasefaa
      181 vngivhdvdv lgagmrlvtl lvdpdglykm srlyitpdgf ffrvhilald ssschkpcpe
      241 fkpgsryivm ghiyhkrrql psallqvlrg rlrpgdglir gsssyvkrfn rkrewqvrga
      301 thtqci
```

**B**

**NP_001156945.2 UPF0450 protein C17orf58 homolog isoform 1 precursor [Mus musculus]**

Sequence ID: **Query_7620654** Length: **306** Number of Matches: **1**

| Score | Expect | Method | Identities | Positives | Gaps |
| --- | --- | --- | --- | --- | --- |
| 435 bits(1118) | 1e-158 | Compositional matrix adjust. | 245/340(72%) | 263/340(77%) | 35/340(10%) |

```
Query  1    MTARAFWLLCLIVGSSPEAPVAERKTSPPHSRKPDSRGCPSAEETPGPRAQPLLEAPQRP  60
            MTARA WLLCLIVG SPEAPVAERK  PPH RKPDSR      ETPGPRAQPL E  +RP
Sbjct  1    MTARALWLLCLIVGWSPEAPVAERKAPPPH-RKPDSR------ETPGPRAQPLPEFSRRP  53

Query  61   RAAEVAPAARAWPDPRRRKPPPPADNQASFREAARAPAGPPGPRLAQAENRASPRREPAS  120
            RAA   P  RAWPDPRRRK  PPADN+A FR+A  APA  PGPRLAQAENRASP
Sbjct  54   RAAYAGP--RAWPDPRRRKTAPPADNRAGFRDAVHAPAALPGPRLAQAENRASP-----P  106

Query  121  EDAPRRARSRALRFPAARPPALATEGSAGHAHPNRPRAAALAPGPAPAPPPRFSLSFGLS  180
            ED+PRRA SRA+R P AR        +A  AHPNRPRAAA   G   A          LS
Sbjct  107  EDSPRRALSRAVRPPGAR--------AASPAHPNRPRAAAQPSGTPQA----------LS  148

Query  181  PPQRDAEPGAEPCARACRSDLDEREAFCESEFA-VNGIVHDVDVLGAGIRLVTLLVDRDG  239
            P   D EP  + CARAC +D DE EA+C SEFA VNGIVHDVDVLGAG+RLVTLLVD DG
Sbjct  149  P--EDREPETQSCARACSADADEWEAYCASEFAAVNGIVHDVDVLGAGMRLVTLLVDPDG  206

Query  240  LYKMNRLYLTPDGFFFRVHMLALDSSSCNKPCPEFKPGSRYIVMGHIYHKRRQLPTALLQ  299
            LYKM+RLY+TPDGFFFRVH+LALDSSSC+KPCPEFKPGSRYIVMGHIYHKRRQLP+ALLQ
Sbjct  207  LYKMSRLYITPDGFFFRVHILALDSSSCHKPCPEFKPGSRYIVMGHIYHKRRQLPSALLQ  266

Query  300  VLRGRLRPGDGLLRSSSSYVKRFNRKREGQIQGAIHTQCI  339
            VLRGRLRPGDGL+R SSSYVKRFNRKRE Q++GA HTQCI
Sbjct  267  VLRGRLRPGDGLIRGSSSYVKRFNRKREWQVRGATHTQCI  306
```

**Supplementary Figure 10. Domain architecture of murine C17orf58 ortholog Ndcp and sequence alignment with human C17orf58.**

A. Domain annotation of the murine C17orf58 ortholog (1810010H24Rik / Ndcp; NP_001156945.2) showing a predicted N-terminal signal peptide (aa 1–22), an extended disordered/low-complexity region (aa ~18–160), and a conserved C-terminal NTR-like domain (aa ~154–284). Domain annotations are derived from NCBI and conserved domain database (CDD) predictions.

B. Pairwise BLAST alignment between human C17orf58 (339 aa) and murine Ndcp (306 aa) showing ~72% amino acid identity. Insertions and deletions (~10% gaps) are primarily localized to the N-terminal region.

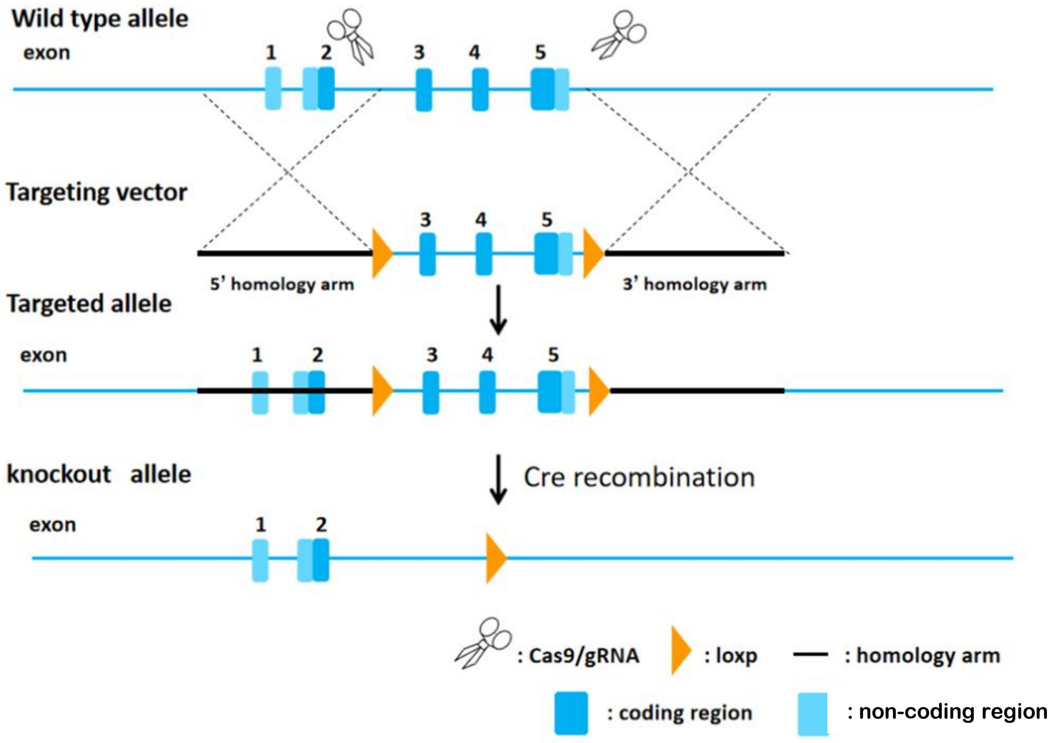


**Supplementary Figure 11. Generation of a conditional *Ndcp* knockout allele using CRISPR/Cas9-mediated genome editing.**

Schematic overview of the strategy used to generate a conditional knockout mouse model targeting the *Ndcp* (1810010H24Rik) locus. The wild-type allele consists of five exons, with the coding region predicted to encode a 306 amino acid protein. A CRISPR/Cas9-based targeting approach was employed to introduce loxP sites flanking exons 3–5 via homologous recombination using a donor construct containing 5′ and 3′ homology arms. This generates the floxed (targeted) *Ndcp* allele, in which the critical coding exons are conditionally removable. Upon Cre recombinase expression, recombination between loxP sites results in excision of exons 3–5, producing a *Ndcp* knockout allele that disrupts the coding sequence and is predicted to result in loss of gene function. Scissors indicate Cas9/gRNA cleavage sites; orange triangles denote loxP sites; black lines represent homology arms; dark blue boxes indicate coding regions and light blue boxes indicate non-coding regions.

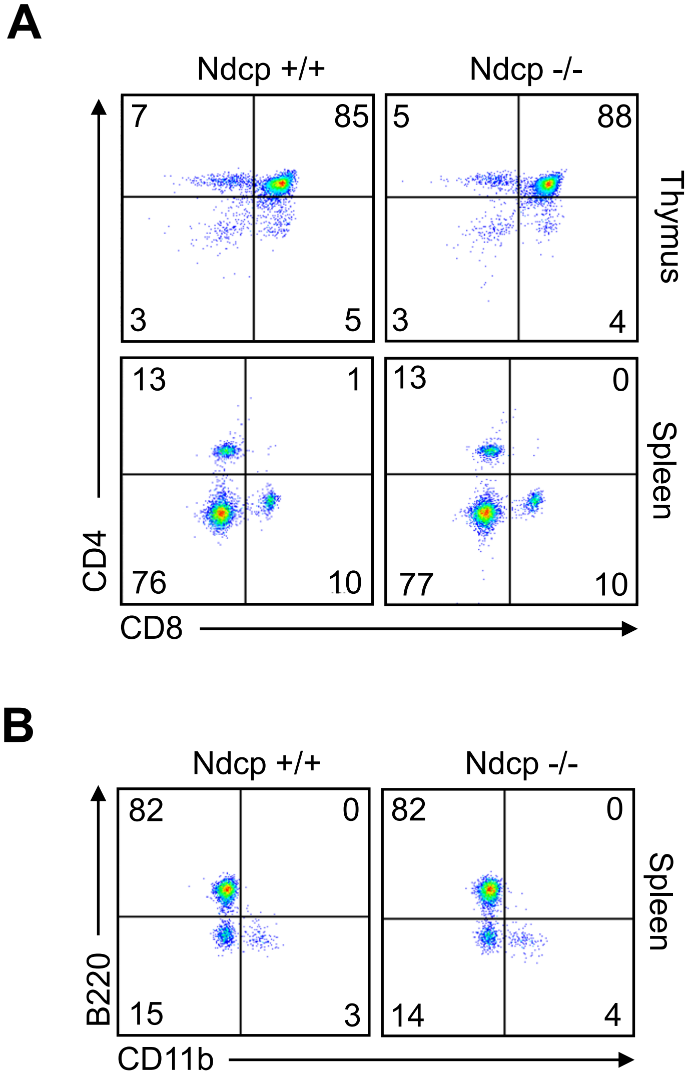


**Supplementary Figure 12. T- and B-cell populations in the thymus and spleen of *Ndcp* wild-type and knockout mice.**

A. Representative flow cytometry plots showing CD4 versus CD8 expression in thymocytes (top) and splenocytes (bottom) from $Ndcp^{+/+}$ and $Ndcp^{-/-}$ mice. Thymic populations include double-negative ($CD4^-CD8^-$), double-positive ($CD4^+CD8^+$), and single-positive $CD4^+$ and $CD8^+$ subsets. Splenic T cell populations are similarly displayed. Percentages of cells within each quadrant are indicated.

B. Representative flow cytometry plots of splenocytes stained for B220 and CD11b to assess B cell ($B220^+$) and myeloid ($CD11b^+$) populations in $Ndcp^{+/+}$ and $Ndcp^{-/-}$ mice. Percentages of cells within each quadrant are shown. Overall, no major differences in the distribution of T cell, B cell, or myeloid populations were observed between genotypes.

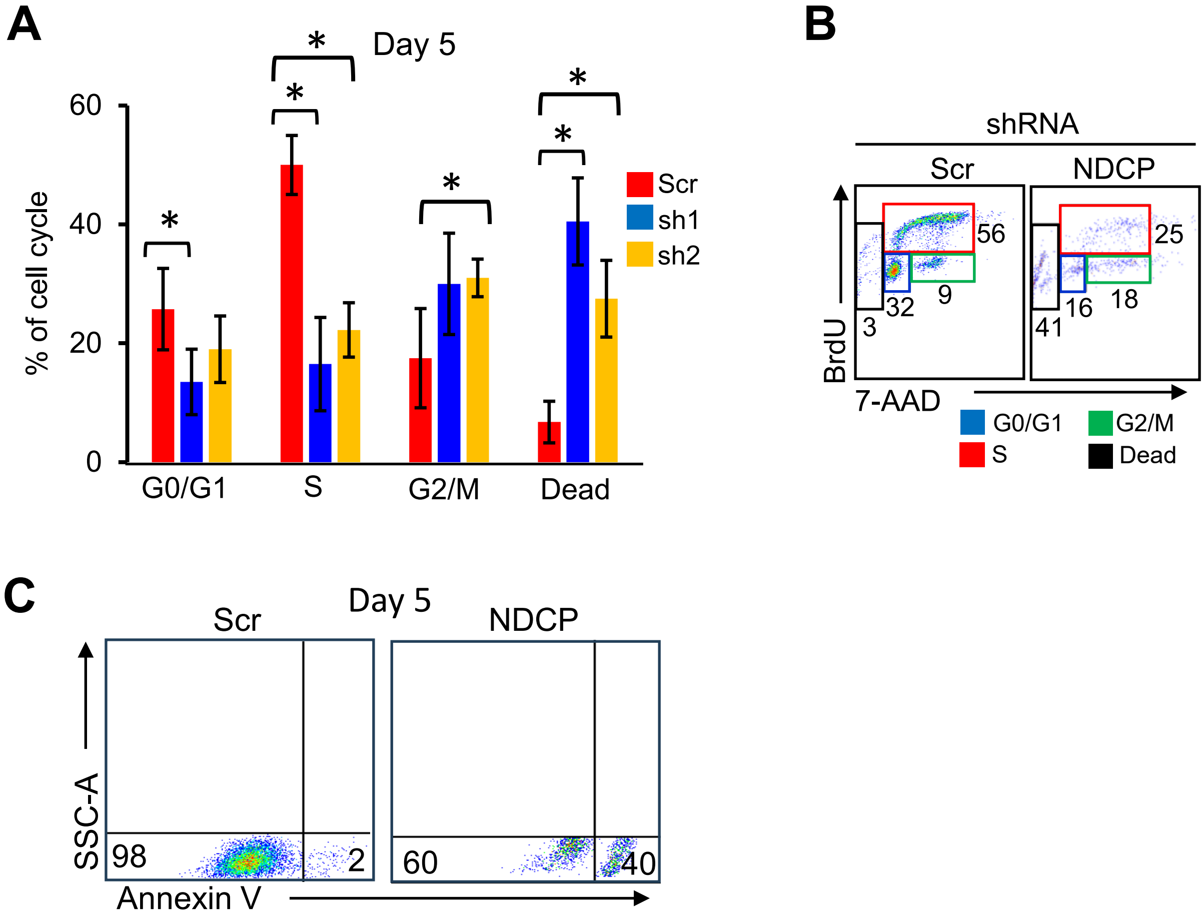


**Supplementary Figure 13. Cell cycle distribution and apoptosis analysis following shRNA-mediated NDCP knockdown in Jurkat cells at day 5.**

A. Quantification of cell cycle distribution and cell death in Jurkat cells transduced with scramble shRNA (Scr) or NDCP-targeting shRNAs (sh1 and sh2) at day 5 following transduction. Data are presented as a percentage of cells in each category. * indicates $p<0.05$.

B. Representative BrdU/7-AAD FACS plots showing cell cycle distribution in Jurkat cells transduced with scramble shRNA (Scr) or NDCP shRNA at day 5.

C. Representative Annexin V staining plots showing apoptotic cells in Jurkat cells transduced with scramble shRNA (Scr) or NDCP shRNA at day 5.

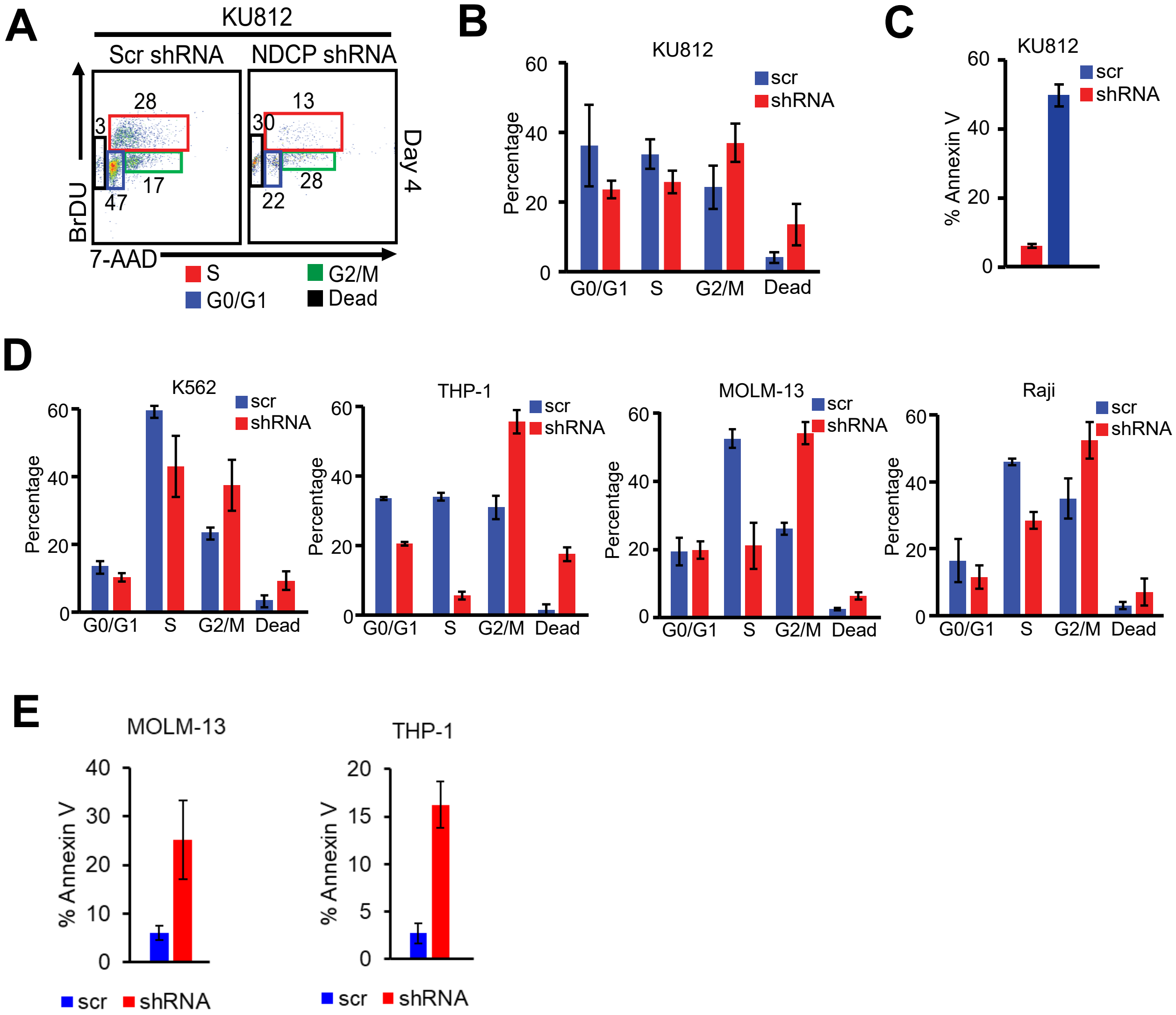


**Supplementary Figure 14. NDCP depletion induces apoptosis in hematologic cell lines.**

A. Representative examples of FACS diagrams obtained from cell cycle analysis of KU812 (chronic myelogenous leukemia) cells transduced with lentiviruses encoding scramble or NDCP shRNAs. The indicated percentages of cells in the G0/G1 (blue), S (red), G2/M (green) phases, and dead cells (black) were determined by the BrdU incorporation and 7-ADD staining 5 days after transduction.

B. An average percentage obtained from the cell cycle analysis of samples prepared as in (**A**) (n=2).

C. An average percentage obtained from Annexin V experiments on samples prepared as in (**A**) (n=2).

D. An average percentage obtained from the cell cycle analysis of THP-1 (acute monocytic leukemia), K562 (chronic myelogenous leukemia), MOLM-13 (acute myeloid leukemia), and Raji (Burkitt's lymphoma) cells prepared as described in (**A**) (n=2 per cell line).

E. An average percentage of Annexin V positive cells was obtained on the indicated myeloid cell lines transduced with lentiviruses encoding either scramble or NDCP shRNAs, as determined 5 days after transduction (n=2 per cell line).

**A**

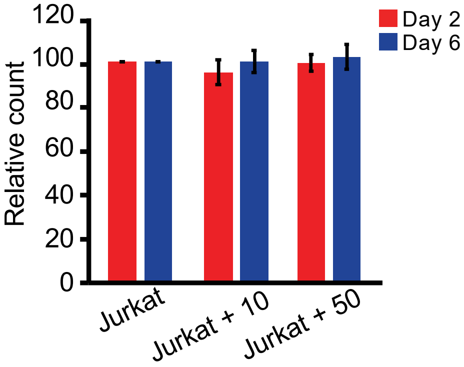


**B**

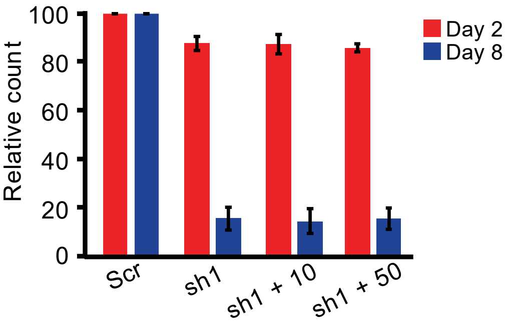


**Supplementary Figure 15. Exogenous NDCP-HA-3XFLAG protein does not affect Jurkat cell growth with or without NDCP depletion.**

A. Jurkat cells were grown in regular RPMI medium with 10% FBS, with or without the addition of concentrated conditioned medium from 293T cells expressing exogenous NDCP-3XFLAG-HA protein. Jurkat +10 indicates addition of 100X concentrated medium at a 1:10 ratio, whereas Jurkat +50 indicates a 1:50 ratio. Concentrated conditioned medium was added every 3 days along with medium change, and cells counted on days 2 and 6. Average relative counts are shown normalized to control cells (Jurkat - no NDCP addition) at first time point (n=3).

B. Jurkat cells expressing NDCP shRNA1 were grown without or with increasing amounts of medium from concentrated conditioned medium from 293T cells expressing exogenous NDCP-3XFLAG-HA protein, as in (A). Concentrated conditioned medium was added to experimental samples every 3 days (at a ratio of 1:10 or 1:50) with the change of medium. Average relative counts are shown, normalized to control cells (transduced with scramble shRNA and no NDCP addition) at first time point (n=3).

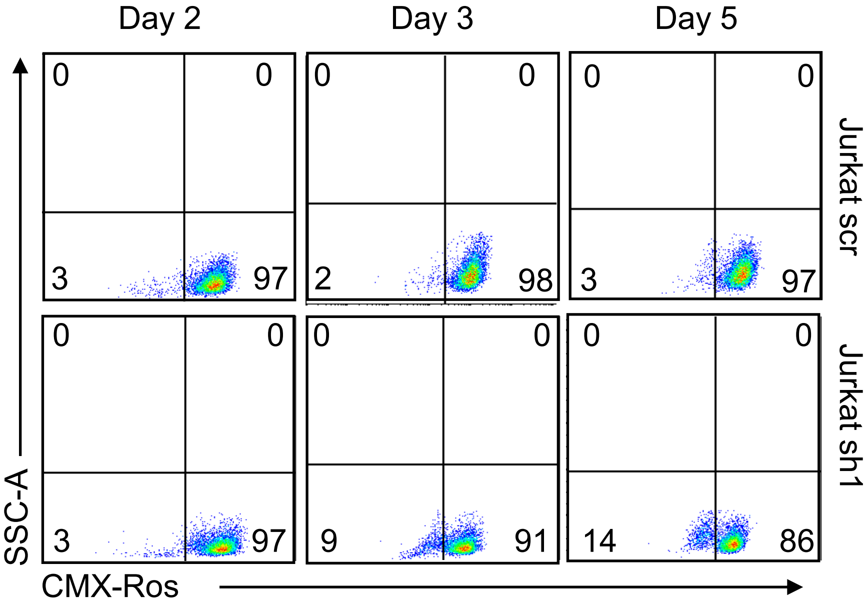


**Supplementary Figure 16. Loss of mitochondrial potential in Jurkat $NDCP^{KD}$ cells**.

Representative example of FACS analysis of changes in mitochondrial potential as measured by MitoTracker Red CMXRos (CMX-Ros). Jurkat cells were transduced with scramble shRNA (scr) or NDCP shRNA1 (sh1) and stained. The change in CMX-Ros negative population in FACS live gate over time is indicated.

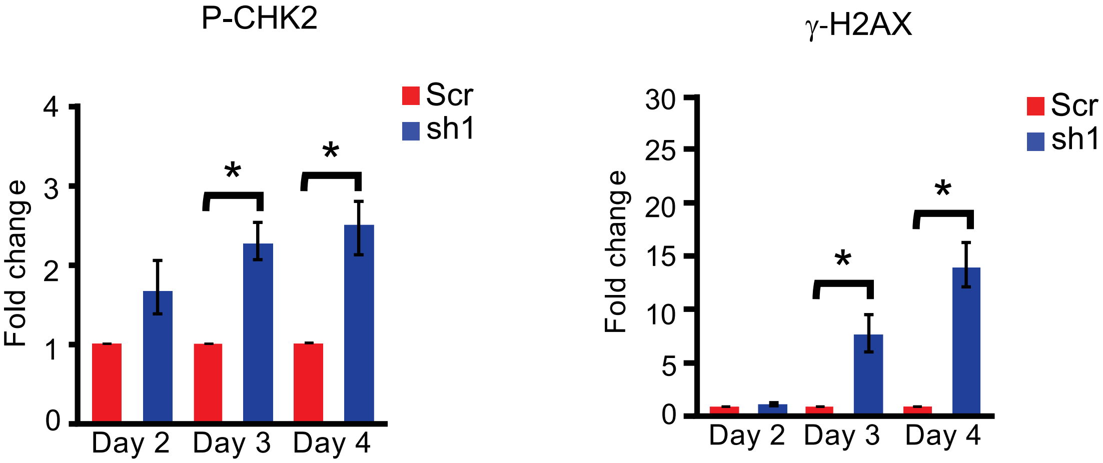


**Supplementary Figure 17. Quantification of immunoblots presenting DNA damage markers analysis in Jurkat cells.**
Bar graphs show relative CHK-2 (P-T68) and γ–H2AX (P-S139) protein levels in Jurkat cells transduced with NDCP shRNA, collected at the indicated time points. Fold changes in protein levels in experimental samples were calculated from densitometric analysis of HSC70-normalized immunoblot signals relative to the normalized values of control samples transduced with scramble shRNA (n=3). A representative example of an immunoblot image is presented in **Fig. 5G** of the main manuscript.

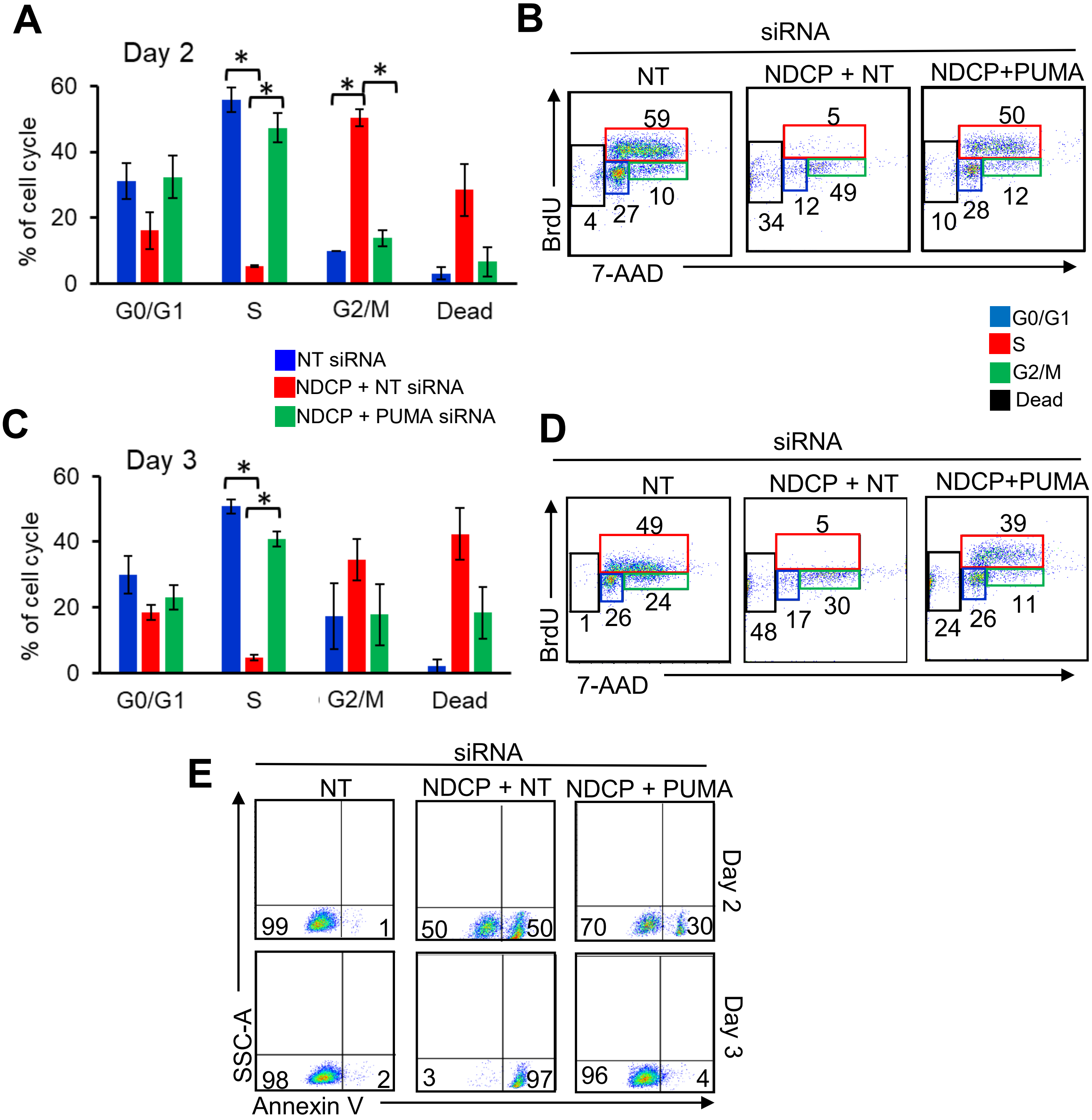


**Supplementary Figure 18. Cell cycle distribution and apoptosis analysis following siRNA-mediated NDCP knockdown in Jurkat cells.**

A. Quantification of cell cycle distribution and cell death in Jurkat cells transfected with non-targeting siRNA (NT), NDCP + NT siRNA, or NDCP + PUMA siRNA at day 2 following transfection. Data are presented as a percentage of cells in each category (n=3).

B. Representative BrdU/7-AAD flow cytometry plots showing cell cycle distribution at day 2.

C. Quantification of cell cycle distribution and cell death at day 3 following transfection. * indicates $p<0.05$.

D. Representative BrdU/7-AAD flow cytometry plots showing cell cycle distribution at day 3.

E. Representative Annexin V flow cytometry plots showing apoptotic cells at day 2 and 3.

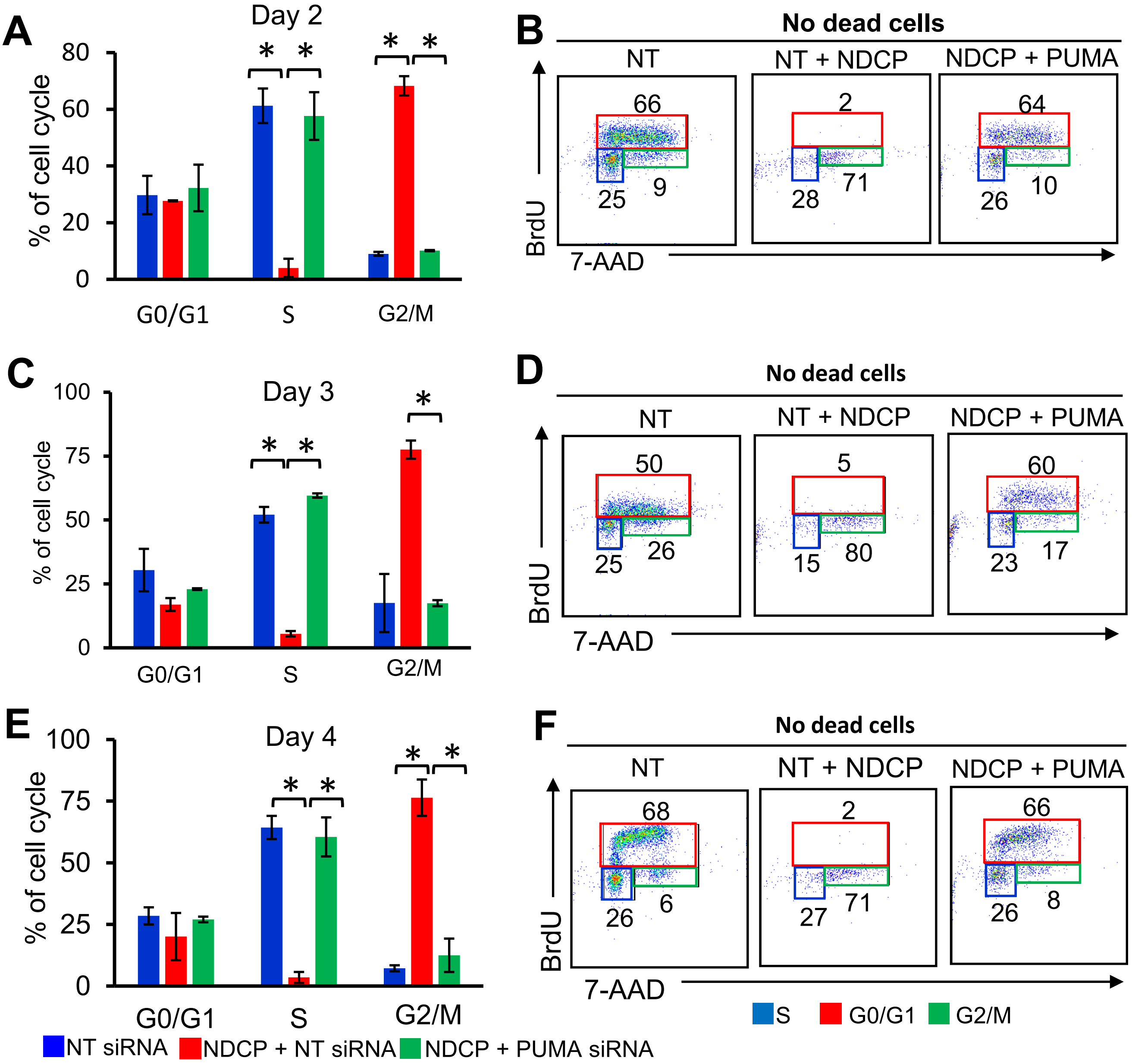


**Supplementary Figure 19. Cell cycle analysis following siRNA-mediated NDCP knockdown, with dead cells excluded.**

A. Quantification of cell cycle distribution in Jurkat cells transfected with non-targeting siRNA (NT), NDCP + NT siRNA, or NDCP + PUMA siRNA at day 2 following transfection. Dead cells were excluded from the analysis. Data are presented as percentage of cells in each category.

B. Representative BrdU/7-AAD flow cytometry plots showing cell cycle distribution at day 2 with dead cells excluded. Numbers within plots indicate the percentage of cells in the indicated gates.

C. Quantification of cell cycle distribution at day 3 with dead cells excluded.

D. Representative BrdU/7-AAD flow cytometry plots showing cell cycle distribution at day 3 with dead cells excluded.

E. Quantification of cell cycle distribution at day 4 with dead cells excluded.

F. Representative BrdU/7-AAD flow cytometry plots showing cell cycle distribution at day 4 with dead cells excluded.
